# Seq2Pheno Enables Transcriptomic Phenotyping of Muscle Repair Across Regenerative Interventions and Human Trauma Injury

**DOI:** 10.64898/2026.12.02.770936

**Authors:** Peng Jiang, Archana Prabahar, Mahesh Ramamoorthy, Gowsia Banu Shaik, Qiwei Li, Chengyu Jiang, Bryan Brown, Shanae Butler, Mangesh Kulkarni, Ruben Zamora, Jinling Yin, Itzhaq Cohen-Karni, Samuel Gershanok, Omid Veiseh, Christian Schreib, Seth Schöbel, Eric Gann, Michael Rouse, Felipe Lisboa, Raghav Garg, Vincent Anto, Raphael Crum, Scott Johnson, Stephen Badylak

## Abstract

Tissue phenotypes such as fibrosis, macrophage polarization, and regenerative responses are commonly evaluated using histology and immunohistochemistry (IHC). While informative, these approaches are labor-intensive, costly, and often impractical for frozen biobank specimens. RNA-seq, by contrast, offers scalable and cost-effective transcriptomic profiling but lacks direct phenotypic readouts. To bridge this gap, we developed Seq2Pheno, an AI/ML tool that trained by paired RNA-seq data with histological and IHC data. We then conducted a large-scale experimental screen of regenerative interventions, and then applied Seq2Pheno for phenotypic characterization, identifying liquid ECM derived from porcine urinary bladder as a consistent suppressor of inflammation and fibrosis. Luminex and ELISA assays independently validated the anti-inflammation and anti-fibrosis role of porcine urinary bladder derived liquid ECM. Applied to human combat trauma biobank RNA-seq data, Seq2Pheno imputed tissue phenotypes that recapitulated immune–fibrosis–regeneration relationships and predicted multiple organ dysfunction syndrome with 78% accuracy. Seq2Pheno provides a standardized, reproducible pipeline for scalable phenotyping of frozen biobanks and therapeutic evaluation, linking transcriptomes to clinically interpretable tissue states.

**Graphic Abstract:** 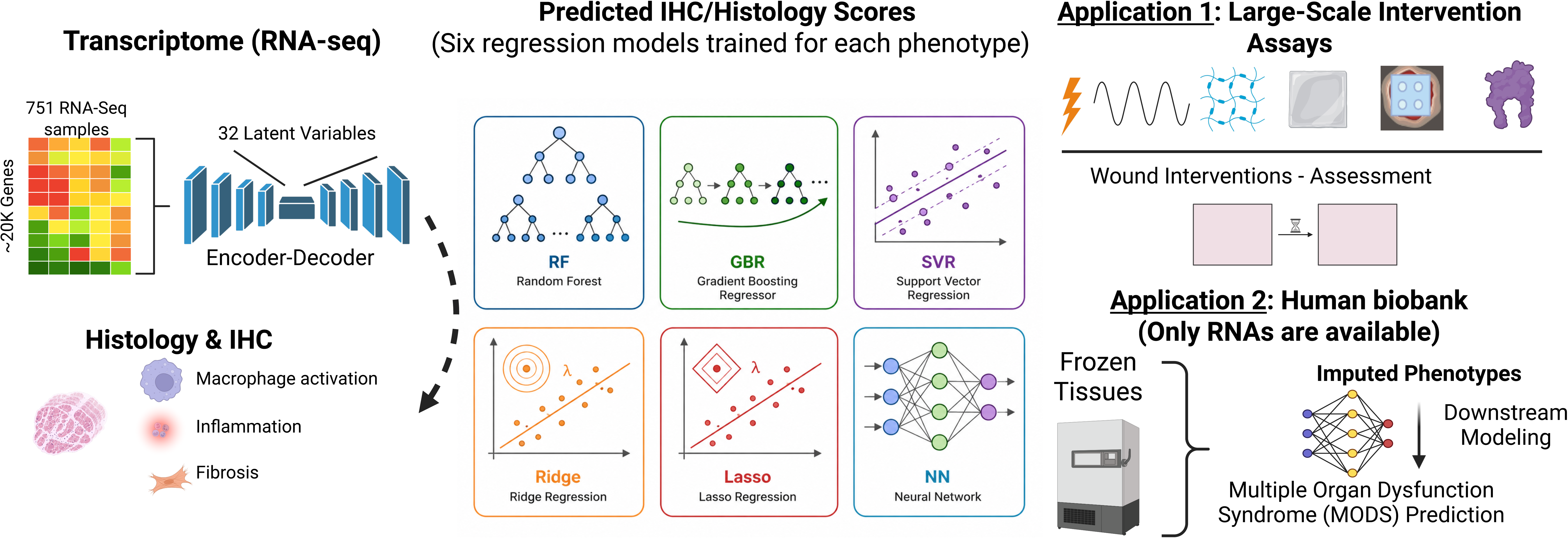

## Introduction

Histological staining and immunohistochemistry (IHC) ^1^ are widely used to quantify tissue-level phenotypes such as fibrosis, inflammation, macrophage activation, and regeneration. However, these assays are labor-intensive, costly, tissue-consuming, and difficult to scale across large numbers of samples, treatment conditions and time points. This limitation is especially important in large *in vivo* perturbation studies and retrospective human biobank cohorts, where histology/IHC measurements are incomplete or unavailable.

RNA sequencing (RNA-seq) has become a scalable, cost-effective, and widely adopted technology for transcriptome-wide profiling across biological systems^2^. It enables the interrogation of both fresh and frozen samples and underpins many large biobank and clinical datasets. Despite its breadth and accessibility, RNA-seq does not directly yield histological phenotypes. Histology reveals tissue phenotypes, while RNA-seq captures transcriptomic states, yet linking these modalities remains a major challenge. The problem is further complicated by the weak and context-dependent relationships between RNA and protein abundance ^3–6^. Proteomics studies have consistently shown that transcript levels explain only a fraction of protein-level variance ^4^. This is because mRNA abundance is shaped by transcriptional and post-transcriptional regulation, whereas protein levels are further influenced by translation, degradation, and localization ^7^. Moreover, antibody-based detection in IHC introduces additional complexity, reflecting localized cellular states and tissue structures that bulk RNA-seq cannot resolve^8^. Together, these factors highlight the difficulty of inferring histological phenotypes directly from transcriptomic data and underscore the need for computational strategies capable of bridging this gap. However, we reason that complex tissue phenotypes leave systems-level footprints in the transcriptome. Fibrosis, inflammation, macrophage activation, and regeneration are accompanied by coordinated transcriptional programs the feedback and response from protein- and tissue-level processes. Therefore, phenotypic states can be inferred using models trained on paired transcriptomic and histological/IHC data.

Recent AI/ML studies have demonstrated that transcriptomic, multi-omics, and multimodal data can support phenotype prediction across diverse biological and clinical contexts, including clinical traits, metabolic phenotypes, drug response, plant phenotypes, and disease-associated molecular signatures ^9–15^. These studies establish the broader feasibility of AI/ML-based phenotype prediction. However, most prior approaches focus on clinical outcomes, molecular subtypes, drug response, or disease signatures rather than estimating quantitative histology- and IHC-derived tissue-status readouts from bulk RNA-seq. Thus, a specific gap remains for predicting immunological and histological phenotypes such as fibrosis, inflammatory signaling, and regenerative activity from transcriptomic data.

To address this gap, we developed Seq2Pheno, an AI/ML framework for predicting immunological and histological tissue phenotypes from RNA-seq data. Seq2Pheno is trained using samples with paired RNA-seq and quantitative histology/IHC measurements. It first transforms RNA-seq data using reference-based normalization and an autoencoder-derived latent transcriptomic representation, then uses phenotype-specific regression models to estimate tissue-level readouts. Once trained, Seq2Pheno can be applied to RNA-seq-only samples, enabling scalable tissue phenotyping when direct staining-based measurements are unavailable or impractical.

We generated a large canine volumetric muscle loss (VML) intervention dataset spanning regenerative treatments and wound-healing time points, with extensive histological staining and IHC quantification performed on a subset of samples. Because these labor-intensive measurements alone provided limited statistical power for treatment comparisons, we applied Seq2Pheno to extend tissue phenotyping across the RNA-seq cohort, identifying liquid extracellular matrix (ECM) hydrogel derived from porcine urinary bladder as associated with reduced fibrosis and inflammation. We further applied Seq2Pheno to an RNA-seq-only human trauma biobank cohort lacking matched histology/IHC measurements. Using the imputed tissue phenotypes as input features, a neural network classifier predicted multiple organ dysfunction syndrome (MODS) with a 78.1% accuracy, supporting the use of RNA-seq-derived tissue phenotypes for clinical outcome modeling. Together, these results demonstrate that Seq2Pheno provides a scalable framework for estimating histology-comparable tissue phenotypes from RNA-seq data in experimental and clinical settings.

## Results

### Seq2Pheno predicts histological phenotypes from transcriptomic profiles

We trained Seq2Pheno on 751 canine wound-healing biopsies with paired RNA-seq and histological data (**Figure 1A**). Gene expression profiles were reduced to 32 latent features, which were then used to train predictive models of tissue phenotypes. These phenotypes included fibrosis measures (α-SMA immunohistochemistry [IHC] density, fibrosis percentage in the transition zone, and semi-quantitative fibrosis score), macrophage states (CD163 IHC density for the anti-inflammatory, M2-like phenotype; IBA-1 and MAC387 for macrophage activation and inflammatory response), inflammatory signaling (TNF-α), and regenerative markers (PAX7).

**Figure 1.**
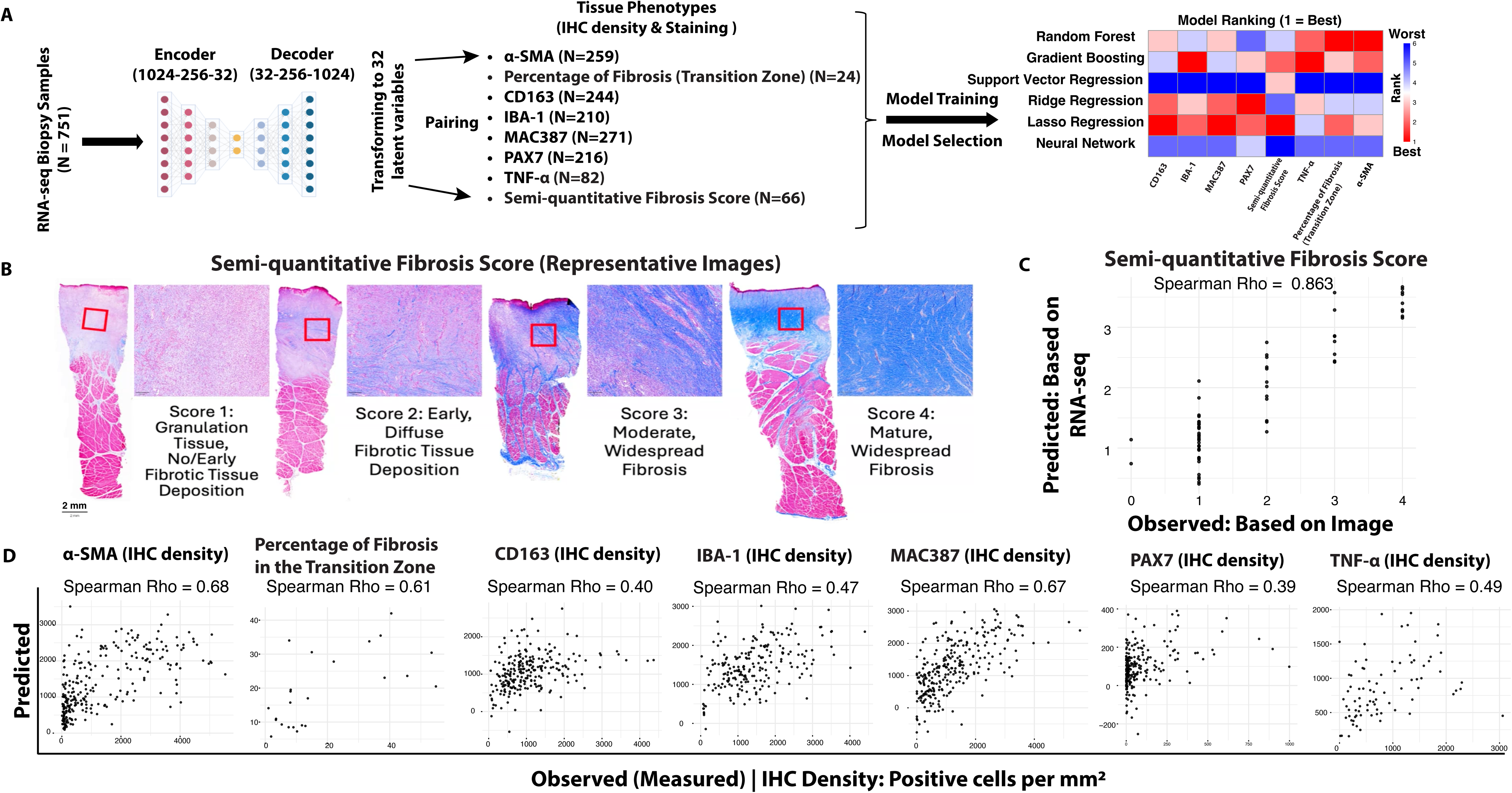
Seq2Pheno training workflow and model performance. **(A)** Workflow of Seq2Pheno. Paired RNA-seq and histological datasets (IHC density and Masson’s Trichrome staining) were used to train tissue phenotype models. RNA-seq biopsy samples (*N* = 751) were compressed into 32 latent variables via an encoder–decoder framework, followed by model training and selection across multiple machine learning algorithms. The best-performing model was chosen for each tissue phenotype (α-SMA, percentage of fibrosis in the transition zone, CD163, IBA-1, MAC387, PAX7, TNF-α, and semi-quantitative fibrosis score (FS)). (**B)** Representative Masson’s Trichrome staining images illustrating FS grading (Score 1, granulation tissue with minimal fibrosis; Score 2, early diffuse fibrosis; Score 3, moderate widespread fibrosis; Score 4, mature widespread fibrosis). (C) Correlation between observed FS and predicted FS, shown as a representative phenotype. (D) Scatter plots of observed versus predicted values for the remaining seven IHC/histology phenotypes. Together, panels C and D show cross-validated regression performance across all eight phenotype endpoints using the same fixed 32-dimensional latent representation.

Model benchmarking was performed using 5-fold cross-validation across six algorithms: Random Forest, Gradient Boosting, Support Vector Regression, Ridge Regression, Lasso Regression, and a Neural Network (**Figure 1A**). In each fold, models were trained on the training subset and evaluated on held-out validation samples, and model performance was quantified by comparing RNA-seq-predicted values with experimentally measured histological/IHC phenotypes. The best-performing model for each phenotype was selected based on cross-validated Spearman’s rank correlation. Lasso Regression was the top-performing model for CD163, MAC387, and the semi-quantitative fibrosis score. Gradient Boosting performed best for IBA-1 and TNF-α, while Random Forest ranked highest for fibrosis percentage in the transition zone and α-SMA. Ridge Regression was the leading model for PAX7.

Figure 1B shows an example of semi-quantitative fibrosis scoring based on Masson’s Trichrome staining. Representative histological images depict the scoring system, ranging from score 1 (granulation tissue with little or no fibrotic deposition) to score 2 (early, diffuse fibrotic tissue), score 3 (moderate, widespread fibrosis), and score 4 (mature, extensive fibrosis). Cross-validated Seq2Pheno predictions based on RNA-seq recapitulated this gradation of fibrosis severity, showing strong concordance with image-based scoring (Spearman’s ρ = 0.863; Figure 1C). Although semi-quantitative fibrosis score is shown separately as a representative example in Figure 1C, Seq2Pheno was evaluated across all eight available histology/IHC phenotypes. Using the same fixed 32-dimensional latent representation, phenotype-specific regression models were trained and cross-validated for α-SMA, percentage fibrosis in the transition zone, CD163, IBA-1, MAC387, PAX7, TNF-α, and semi-quantitative fibrosis score. Figure 1D shows the corresponding cross-validated predicted-versus-observed comparisons for the remaining seven phenotypes. Across all eight endpoints, Spearman’s rank correlation coefficients between measured and RNA-seq-predicted values ranged from 0.39 for PAX7 to 0.863 for semi-quantitative fibrosis score, indicating that the latent space supports regression across fibrosis, macrophage/inflammatory, and regenerative tissue phenotypes.

To assess whether the regression results were dependent on a single hyperparameter setting, we performed a hyperparameter sensitivity analysis across representative parameter ranges for each model. As summarized in **Supplementary Table S1**, predictive performance was generally stable across reasonable parameter settings for most models. These results support that the overall Seq2Pheno prediction performance was not driven by a single arbitrary parameter choice.

Together, these results demonstrate that Seq2Pheno provides quantitative estimates of diverse histological phenotypes directly from RNA-seq profiles.

### Seq2Pheno extends phenotypic coverage in large-scale perturbation assays

To assess how regenerative interventions influence wound healing, we performed a large-scale perturbation assay that integrated directly measured and Seq2Pheno-predicted tissue phenotypes (**Supplementary Table S2**). In total, ten distinct perturbations were tested: liquid ECM with different applications (ECM-x1, ECM-x3, and ECM-x5), three-dimensional ECM (ECM-3D), electrical stimulation (E-stim), IL-10 protein delivery via a cell factory system, and combinational treatments such as ECM with E-stim or ECM with cHGF (ECM_Plus_cHGFx3, ECMx5_E-stim, ECM_IDT_1x3, and Patch).

We generated time-course data across post-injury days, integrating histological assessments, semi-quantitative fibrosis scoring, and IHC marker observations (Obs) with RNA-seq–based predictions (Pred). Phenotypes included macrophage and regeneration markers: CD163 (Obs = 244, Pred = 507), IBA-1 (Obs = 210, Pred = 541), MAC387 (Obs = 271, Pred = 480), and PAX7 (Obs = 216, Pred = 535), and fibrosis-related measures: α-SMA (Obs = 259, Pred = 492), TNF-α (Obs = 82, Pred = 669), semi-quantitative fibrosis score (Obs = 64, Pred = 504), and percentage fibrosis in the wound transition zone (Obs = 24, Pred = 727). While direct histology provided relatively sparse measurements, the incorporation of Seq2Pheno significantly expanded the coverage, enabling systematic evaluation of treatment-associated changes across the perturbation screening. We applied generalized additive models to assess intervention-associated effects across fibrosis, inflammation, and regeneration (**Supplementary Table S2).** The statistically significant associations (p < 0.05) are shown in **Figure 2**. Liquid ECM hydrogels, delivered at different application frequencies (ECM-x1 = single application, ECM-x3 = three applications, ECM-x5 = five applications), produced the most consistent antifibrotic and anti-inflammatory effects. For example, Liquid ECM-x1 significantly reduced α-SMA, semi-quantitative fibrosis scores, percentage fibrosis in the transition zone, and the inflammatory macrophage marker MAC387. Liquid ECM-x3 further decreased fibrosis measures, lowered the inflammatory cytokine TNF-α, and increased PAX7, consistent with reduced inflammation and enhanced progenitor activation. ECM-x5 similarly reduced fibrosis and TNF-α while increasing PAX7.

**Figure 2.**
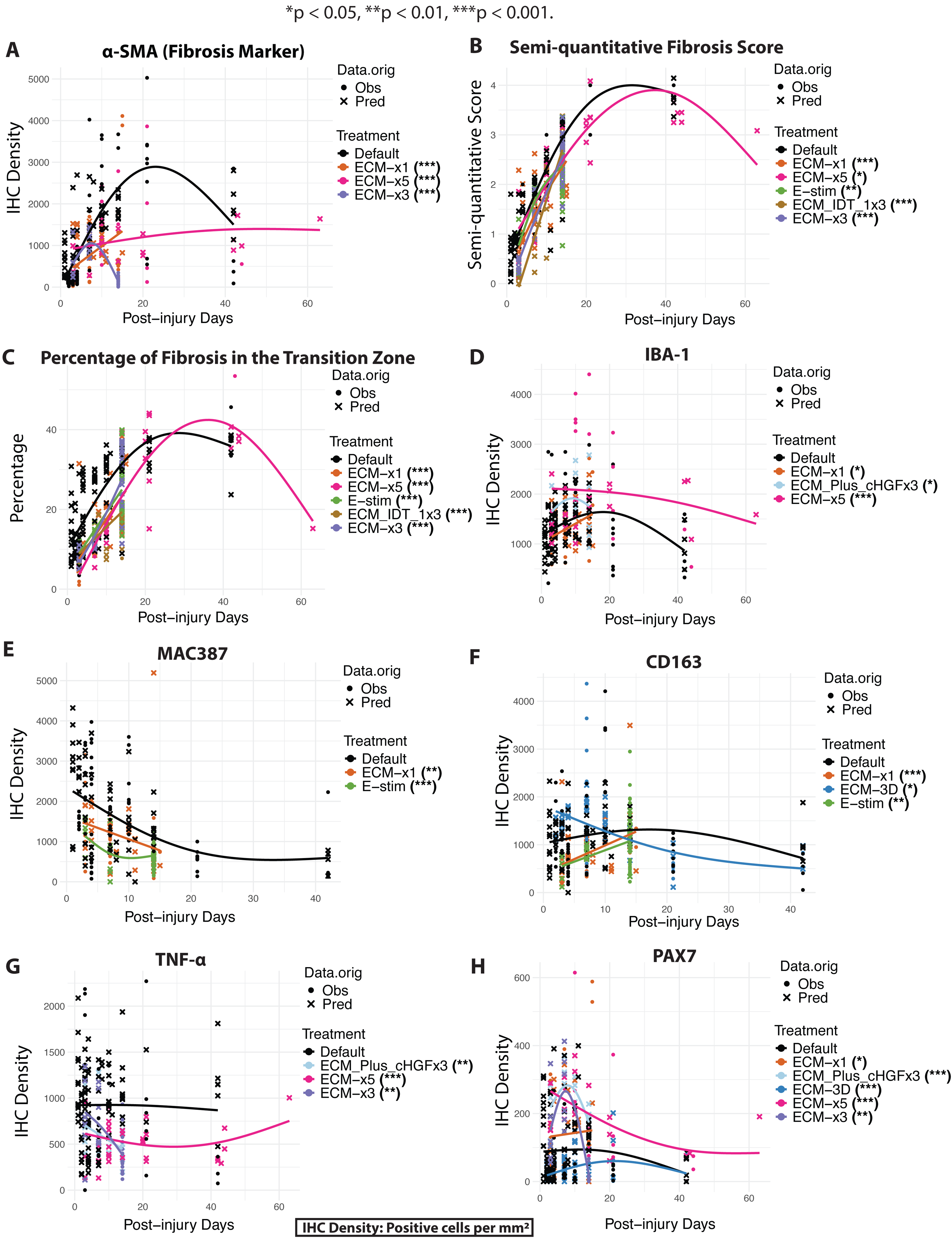
Treatment-associated tissue phenotypes with significant effects relative to untreated controls. Generalized additive models were used to compare treatment groups against the untreated control (Default). Only treatment-specific fitted trajectories with statistically significant differences from the default wound-healing trajectory are shown (*p* < 0.05). Significance levels are indicated as * *p* < 0.05, ** *p* < 0.01, and *** *p* < 0.001. **(A)** α-SMA, **(B)** semi-quantitative fibrosis score, **(C)** percentage fibrosis in the wound transition zone, **(D)** IBA-1, **(E)** MAC387, **(F)** CD163, **(G)** TNF-α, and **(H)** PAX7. Symbols indicate data type: Obs (filled points) represent measured values, and Pred (open points) represent Seq2Pheno predictions. Curves represent GAM-fitted trajectories for Default (black) and significant treatments (colored). Treatments include liquid ECM hydrogels applied at different frequencies (ECM-x1 = single application, ECM-x3 = three applications, ECM-x5 = five applications), E-stim (electrical stimulation therapy), ECM-3D (three-dimensional ECM gel), ECM_IDT_1×3 (liquid ECM hydrogel with the TGF-β inhibitor IDT-1), and ECM plus cHGF (liquid ECM hydrogel supplemented with hepatocyte growth factor).

In contrast to liquid ECM, the 3D printed hydrogel ECM (ECM-3D) failed to reduce fibrosis, but even lowered PAX7, indicating the formation of the ECM (liquid versus 3D) could generate dramatically different treatment outcomes. Liquid ECM supplemented with hepatocyte growth factor (ECM plus cHGF ×3) had partial benefits, reducing TNF-α and increasing PAX7. Incorporation of the TGF-β inhibitor IDT-1 (ECM_IDT_1 ×3) reduced both semi-quantitative fibrosis scores and percentage fibrosis in the transition zone. E-stim reduced fibrosis measures, suppressed MAC387, and lowered fibrosis burden in the transition zone, consistent with broad antifibrotic and anti-inflammatory activity. Overall, liquid ECM hydrogels derived from porcine urinary bladder demonstrated the most consistent antifibrotic, anti-inflammatory, and pro-regenerative effects, while Seq2Pheno enabled scalable phenotypic evaluation beyond the limits of histology.

We further evaluated Seq2Pheno performance under porcine urinary bladder matrix-derived extracellular matrix (ECM-UBM; liquid ECM) treatment. In liquid ECM-treated wounds, observed Histology/IHC-derived measurements and Seq2Pheno-predicted values showed strong concordance across evaluable phenotypes, with Spearman’s ρ ranging from 0.514 to 1.000 (**Supplementary Figure S2**). Strong concordance was observed for IBA-1, TNF-α, and percentage fibrosis in the transition zone, whereas CD163 and PAX7 showed moderate but positive correlations. Semi-quantitative fibrosis score was not included in this treatment-specific paired comparison because sufficient paired liquid ECM-treated samples were not available for this phenotype. We next asked whether Seq2Pheno prediction provides added value beyond observed measurements alone. To test this, we compared significant liquid ECM-associated phenotype changes detected from available direct Histology/IHC measurements with those inferred from RNA-seq-derived Seq2Pheno predictions (**Supplementary Figure S3**). The prediction-based analysis expanded the number of evaluable phenotype–treatment comparisons across immune, regenerative, and fibrotic readouts, thereby increasing statistical coverage and power for detecting liquid ECM-associated wound phenotype changes.

### Independent Luminex^TM^ and ELISA assay confirm anti-inflammatory and anti-fibrotic roles of liquid ECM

To independently validate the role of liquid ECM in inhibiting inflammation and fibrosis, we measured cytokine and chemokine levels in wound biopsies using Luminex™ (TNF-α, MCP-1, and IL-10) and ELISA (IL-33) assays (**Figure 3**). Liquid ECM treatment markedly suppressed key mediators of inflammation and fibrosis, including TNF-α (a pro-inflammatory cytokine), IL-33 (a pro-fibrotic cytokine), and MCP-1 (a pro-inflammatory chemokine). Specifically, liquid ECM significantly reduced TNF-α levels at day 3 (Wilcoxon rank-sum test p = 0.017), and inhibited IL-33 and MCP-1 at day 7 (p = 0.017 and p = 0.015, respectively). In contrast, the anti-inflammatory cytokine IL-10 was significantly elevated by liquid ECM at both day 3 (p = 0.006) and day 7 (p = 0.004). These protein-level measurements provide independent validation that liquid ECM consistently reduces pro-inflammatory and pro-fibrotic signaling while enhancing anti-inflammatory responses during wound healing.

**Figure 3.**
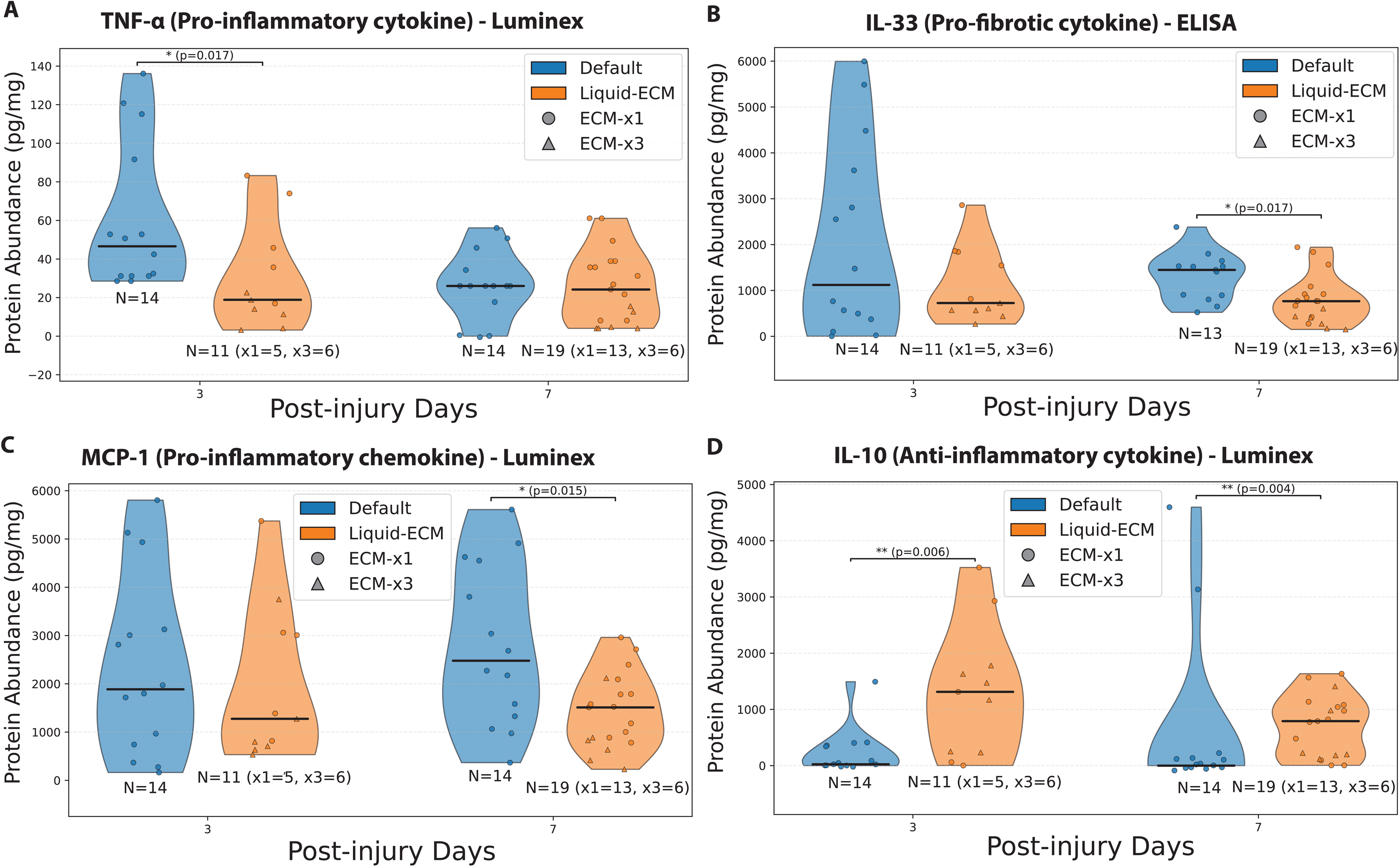
Luminex and ELISA validation of liquid ECM effects on inflammatory and fibrotic mediators. Protein abundance (pg/mg) of **(A)** TNF-α (pro-inflammatory cytokine), **(B)** IL-33 (pro-fibrotic cytokine), **(C)** MCP-1 (pro-inflammatory chemokine), and **(D)** IL-10 (anti-inflammatory cytokine) measured in wound biopsies at post-injury days 3 and 7. Default (blue) and liquid ECM (orange) groups are shown; individual samples are overlaid (ECM-x1, circles; ECM-x3, triangles). Short horizontal bars denote medians, with sample sizes (N) indicated below each violin. Comparisons between Default and liquid ECM were performed using two-sided Wilcoxon rank-sum test (unpaired); significance is indicated above violins by stars (\**p*<0.05; \*\**p*<0.01; \*\*\**p*<0.001) together with numeric *p*-values. Liquid ECM treatment reduced TNF-α, IL-33, and MCP-1 while increasing IL-10, confirming its anti-inflammatory and anti-fibrotic effects.

### Liquid ECM induces genome-wide transcriptomic dynamics during wound healing

We further investigated how liquid ECM affects transcriptomic dynamics during wound healing. We compared transcriptomic profiles of liquid ECM–treated wounds with untreated controls at five post-injury time points representing inflammation (Day 3), transition to proliferation (Day 7), proliferation (Day 10), late proliferation/early remodeling (Day 14), and remodeling (Day 21). Wounds receiving 1×, 3×, or 5× liquid ECM applications were grouped analytically. Samples were not physically pooled before RNA extraction, library preparation, or sequencing; each wound sample was processed and sequenced independently as a biological replicate. The 1×, 3×, and 5× labels indicate the number of repeated applications of the same liquid ECM gel, not different ECM concentrations or intended dose levels. Because this was a longitudinal wound-healing study, additional applications were used at later time points to maintain ECM gel exposure in the wound bed as the material was progressively remodeled or degraded.

Therefore, application number was linked to experimental duration, and was not analyzed as an independent dose-response variable. Liquid ECM induced extensive transcriptomic changes, with thousands of genes differentially expressed across all post-injury time points, suggesting broad liquid ECM–induced transcriptomic alterations during wound healing (**Figure 4A–E**).

**Figure 4.**
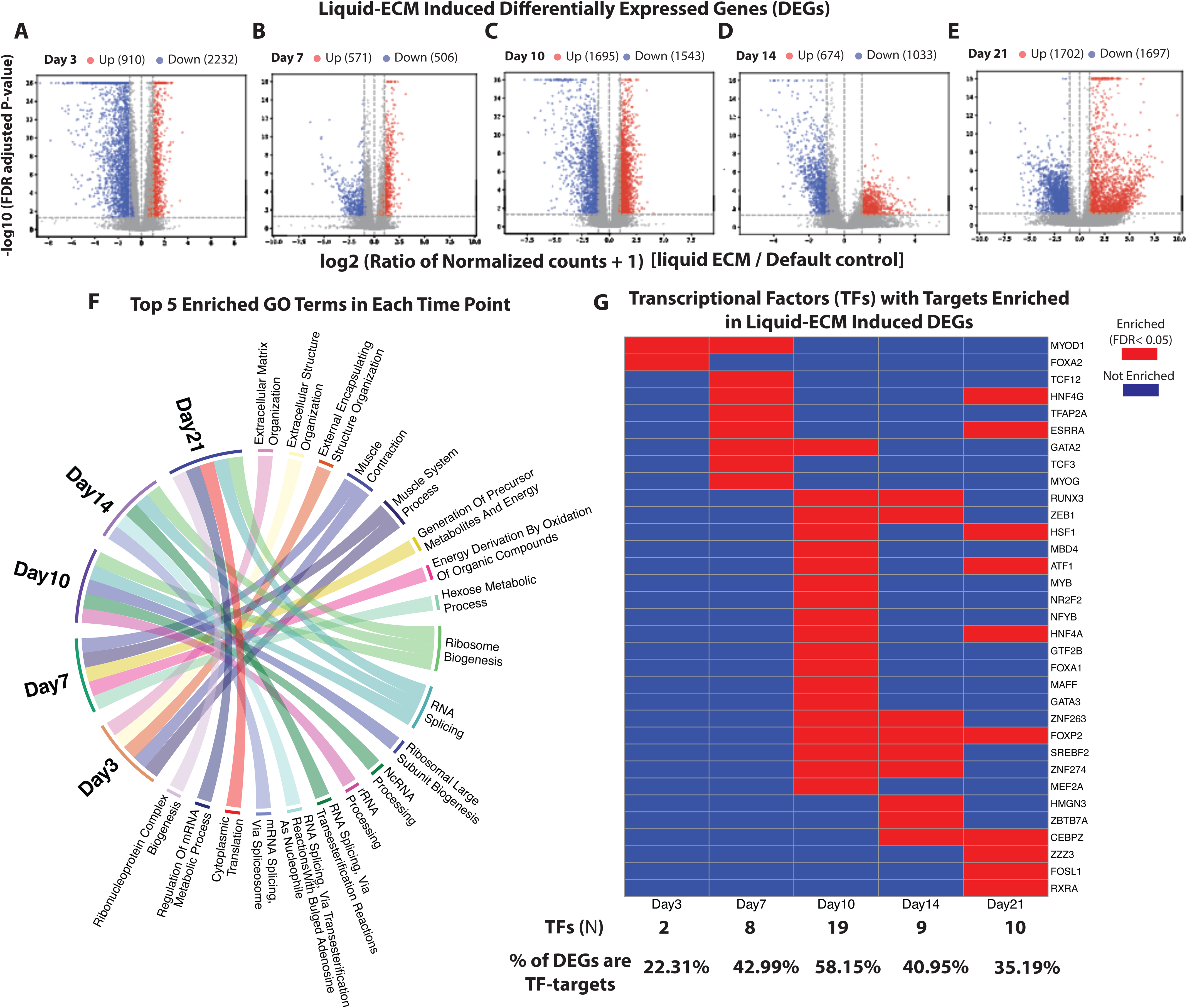
Liquid ECM–Induced Transcriptomic Dynamics Across Wound Healing Time Points. **(A–E)** Differentially expressed genes (DEGs) induced by liquid ECM treatment at sequential wound-healing time points: Day 3, Day 7, Day 10, Day 14, and Day 21. Liquid ECM-treated samples were analytically grouped across 1×, 3×, and 5× application schedules for DEG analysis; samples were not physically pooled before RNA extraction, library preparation, or sequencing. Each wound sample was processed as an independent biological replicate. Biological replicate numbers were: Day 3, control n = 17 and liquid ECM n = 26 (1× n = 15, 3× n = 6, 5× n = 5); Day 7, control n = 17 and liquid ECM n = 24 (1× n = 14, 3× n = 6, 5× n = 4); Day 10, control n = 15 and liquid ECM n = 14 (1× n = 5, 3× n = 0, 5× n = 9); Day 14, control n = 10 and liquid ECM n = 35 (1× n = 14, 3× n = 17, 5× n = 4); and Day 21, control n = 8 and liquid ECM n = 4 (1× n = 0, 3× n = 0, 5× n = 4). The 1×, 3×, and 5× labels indicate repeated applications of the same liquid ECM material and were not treated as independent dose levels. DEGs were defined by ≥2-fold change in the ratio of “*normalized mapping counts + 1”* and FDR adjusted p-value < 0.05. Volcano plots show upregulated genes (red), downregulated genes (blue), and non-significant genes (grey). Numbers of up- and downregulated genes are indicated above each plot. **(F)** Gene Ontology (GO) enrichment analysis of DEGs. A circos plot illustrates that different time points are associated with distinct functional categories, highlighting shifts in dominant biological processes across healing stages — including extracellular matrix organization, immune response, metabolism, ribosome biogenesis, and cell cycle regulation. **(G)** Transcription factor (TF) enrichment analysis of liquid ECM–induced DEGs. Heatmap displays TFs with significant target enrichment (FDR adjusted p-value < 0.05) across time points. The identified TFs represent key candidate regulators that could drive the extensive, genome-wide transcriptomic changes observed in response to liquid ECM.

We next performed Gene Ontology (GO) enrichment analysis of the DEGs (**Supplementary Table S3)**. The top five enriched biological processes were identified for each post-injury time point, showing that different biological processes were enriched across the course of healing. At Day 3, enrichment was largely associated with extracellular matrix organization and muscle-related processes. At Day 7, enriched categories reflected energy metabolism and carbohydrate metabolic pathways. At Day 10, categories shifted toward ribosome biogenesis and RNA processing. At Day 14, enrichment remained centered on RNA splicing and ribonucleoprotein complex biogenesis. At Day 21, the top categories continued to include RNA splicing and ribosome biogenesis, along with cytoplasmic translation and regulation of mRNA metabolism (**Figure 4F**).

To identify potential master regulators underlying the transcriptomic dynamics, we performed transcription factor (TF) enrichment analysis. We identified 33 TFs across all post-injury time points, most of which were time-point dependent, with their targets enriched among the liquid ECM–induced differentially expressed genes (DEGs). Their targets accounted for a substantial fraction of the DEGs at each time point (**Figure 4G**), indicating that liquid ECM–induced transcriptomic dynamics could be coordinated through a limited number of upstream regulators. For example, two TFs were enriched at Day 3, yet their targets accounted for 22.31% of DEGs, whereas 19 TFs enriched at day 10, covering 58.2% of DEGs. These 33 TFs are potentially responsible for liquid ECM induced broad transcriptomic changes.

### Seq2Pheno enables phenotype imputation from human trauma biobank RNA-seq data

Frozen tissue specimens or extracted RNA are commonly preserved in clinical biobanks, enabling retrospective RNA-seq analysis. However, matched histological and IHC measurements are often unavailable because staining-based phenotyping requires suitable tissue preservation, sectioning, staining, imaging, and quantitative analysis, and can be difficult to perform retrospectively on limited archived specimens. Seq2Pheno was designed to address this gap by imputing immunological and histological tissue-status phenotypes from transcriptomic profiles. To evaluate this RNA-seq-only biobank use case, we generated RNA-seq from available RNA isolated from muscle biopsies of patients with combat-related traumatic injuries and applied Seq2Pheno to infer tissue-status phenotypes directly from the transcriptomes. As shown in **Figure 5A**, TNF-α (inflammation) correlated positively with IBA-1 (macrophage activation; Spearman’s ρ = 0.36). Fibrosis measures covaried strongly, including α-SMA with the semi-quantitative fibrosis score (FS), α-SMA with the percentage of fibrosis in the transition zone (PF-TZ), and FS with PF-TZ (Spearman’s ρ = 0.78, 0.75, 0.78, respectively). In contrast, CD163⁺ M2-like immunoregulatory macrophages (anti-inflammatory subtype) were negatively correlated with fibrosis (CD163–α-SMA, CD163–FS, CD163–PF-TZ: Spearman’s ρ = −0.50, −0.32, −0.42) and positively associated with regeneration (CD163–PAX7: Spearman’s ρ = 0.32). Consistent with a fibrosis–regeneration trade-off, PAX7 (muscle regeneration) was inversely related to fibrosis (PAX7–α-SMA, PAX7–FS, PAX7–PF-TZ: Spearman’s ρ = −0.52, −0.62, −0.31).

**Figure 5.**
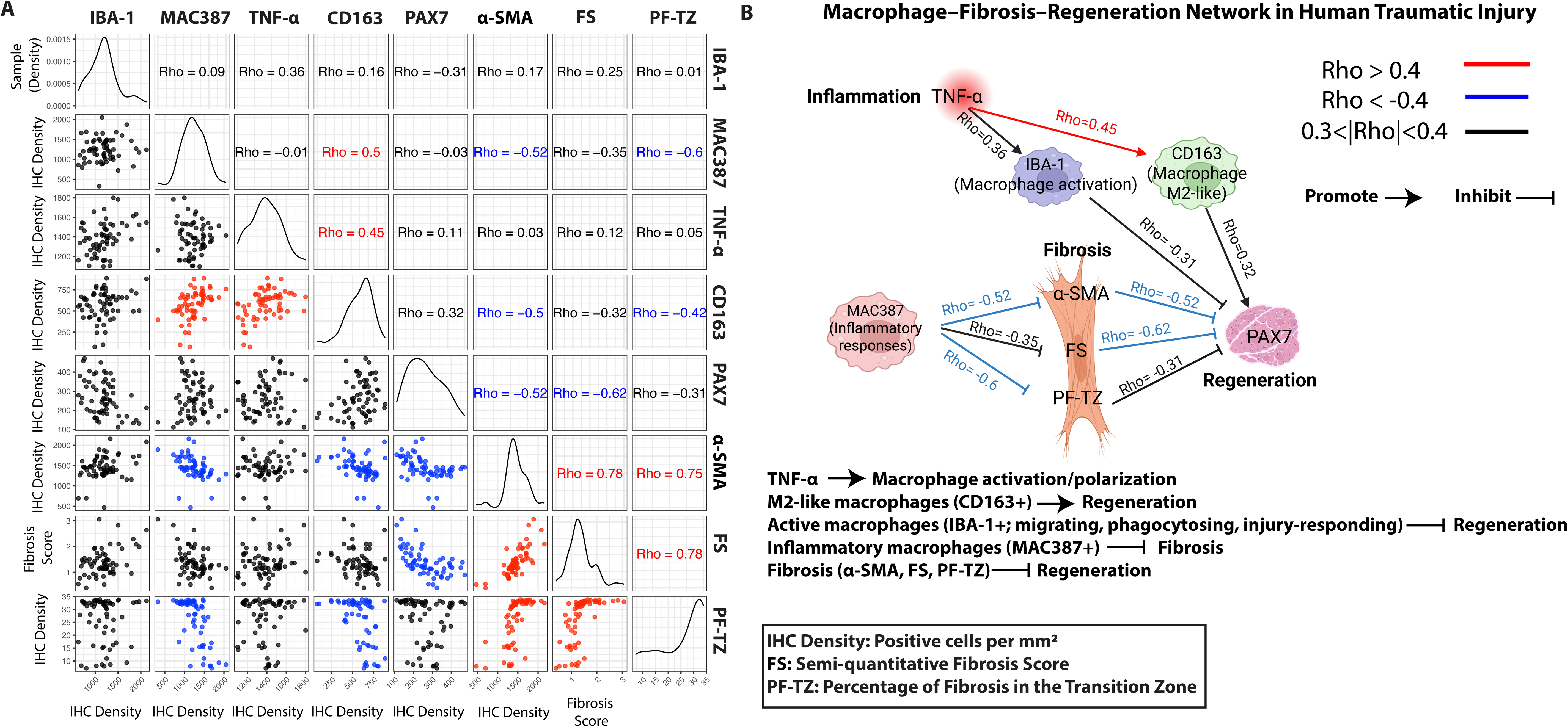
Data-driven tissue-phenotype correlations in human combat trauma wounds (VML). **(A)** Pairwise correlations of Seq2Pheno imputed phenotypes from RNA seq of biopsies from human combat trauma injuries causing volumetric muscle loss (VML; bomb explosions and/or gunshots). Phenotypes include inflammatory (TNF α), macrophage subsets (IBA-1, activation; MAC387, inflammatory; CD163, immunoregulatory/M2 like), fibrotic (α-SMA, semi-quantitative fibrosis score [FS], percentage fibrosis in the transition zone [PF-TZ]), and regenerative (PAX7) markers. Scatterplots show Spearman’s Rho, colored by threshold (red, Rho > 0.4; blue, Rho < – 0.4; black, otherwise). **(B)** Network visualization of a representative subset of correlations (edges shown for |Rho| ≥ 0.3) highlighting competing mechanisms linking macrophage phenotypes, fibrosis, and regeneration: TNF α promotes macrophage activation/polarization; fibrosis (α-SMA, FS, PF-TZ) inhibits regeneration (PAX7); CD163+ M2 like macrophages promote regeneration; IBA-1+ macrophages inhibit regeneration; and MAC387+ inflammatory macrophages inhibit fibrosis. Edge colors indicate correlation sign/threshold (red, Rho > 0.4; blue, Rho < –0.4; black, 0.3 < |Rho| < 0.4), as in (A).

**Figure 5B** visualizes a representative subset of these associations, highlighting competing mechanisms whereby fibrosis inhibits regeneration (PAX7; Spearman’s ρ = −0.52 to −0.31), CD163⁺ M2-like macrophages promote regeneration (CD163–PAX7: Spearman’s ρ = 0.32), and macrophage programs diverge—with IBA-1 associated with reduced regeneration (IBA-1– PAX7: Spearman’s ρ = −0.31) while CD163 promotes it—linking macrophage polarization to the fibrosis–regeneration balance. These results suggest that Seq2Pheno can recover biologically coherent correlative relationships among immune, fibrotic, and regeneration-associated tissue-status phenotypes from RNA-seq-only human biobank samples, providing interpretable phenotype-level features for downstream clinical association and outcome modeling. We next examined how Seq2Pheno-imputed phenotypes related to clinical variables. Fibrosis burden increased with time since injury (semi-quantitative fibrosis score vs. days post-injury, Spearman’s ρ = 0.27, P = 0.03; **Figure 6A**). CD163 levels correlated with wound size (Spearman’s ρ = 0.32, P = 0.01; **Figure 6B**), consistent with greater infiltration of M2-like macrophages in larger wounds.

**Figure 6.**
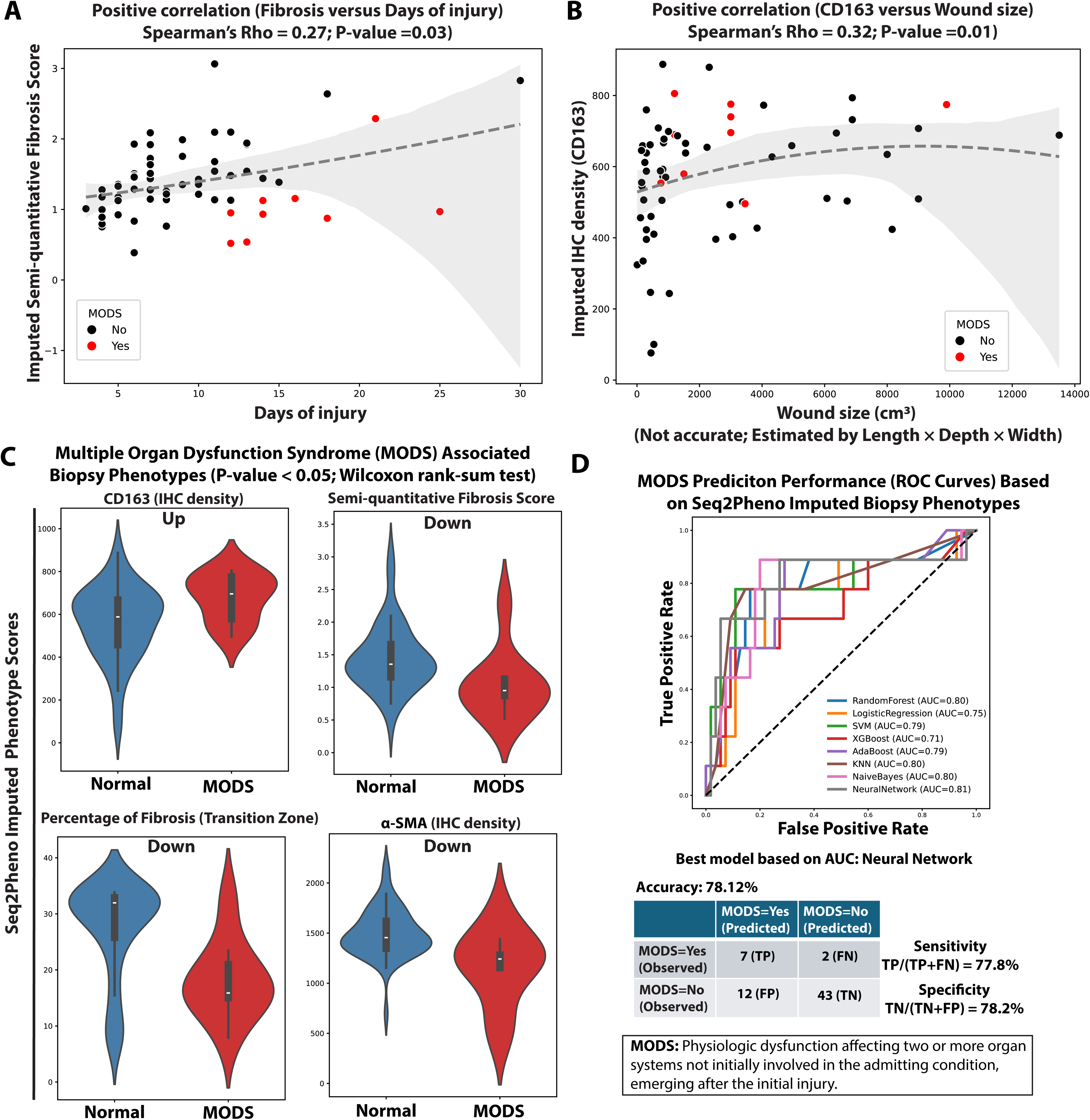
Associations between Seq2Pheno-imputed phenotypes and clinical outcomes in human combat trauma wounds (VML). **(A)** Fibrosis burden increased with time since injury (semi-quantitative fibrosis score vs. days post-injury, Spearman’s ρ = 0.27, *P* = 0.03). **(B)** CD163 levels correlated with wound size (Spearman’s ρ = 0.32, *P* = 0.01). **(C)** Multiple organ dysfunction syndrome (MODS) cases exhibited higher CD163 expression, but lower fibrosis loading (FS, PF-TZ, α-SMA) compared to non-MODS (*P* < 0.05, Wilcoxon rank-sum test). **(D)** Machine-learning models trained on Seq2Pheno-imputed phenotypes predicted MODS; the neural network achieved the best performance (AUC = 0.81; accuracy 78.1%, sensitivity 77.8%, specificity 78.2%).

We then assessed multiple organ dysfunction syndrome (MODS), a frequent complication of severe trauma. Compared with non-MODS cases, MODS samples showed higher CD163 expression but lower fibrosis markers—including FS, PF-TZ, and α-SMA (Wilcoxon rank-sum test P < 0.05 for all; **Figure 6C**). Using these Seq2Pheno-derived phenotypes as input features, we trained multiple machine-learning models to predict MODS. A neural network classifier achieved the best performance (area under the curve, AUC = 0.81), with 78.1% accuracy, 77.8% sensitivity, and 78.2% specificity (**Figure 6D**).

Together, these findings demonstrate that Seq2Pheno can be directly applied to clinical biobank RNA-seq samples, yielding tissue-level phenotypes that both recapitulate clinical associations and provide predictive features for outcomes such as MODS.

## Discussion

We developed Seq2Pheno, an AI/ML framework that maps transcriptomes to histology-derived phenotypes. The central challenge is that histology and RNA-seq interrogate tissue through distinct modalities: histology distills architectural and cellular context into interpretable scores and values, whereas RNA-seq captures transcriptome-wide molecular signatures that complement these features. Seq2Pheno addresses this by compressing high-dimensional transcriptomes into a stable 32-feature latent space using an encoder–decoder (autoencoder) model, and then training phenotype-specific predictors on the paired histology/IHC subset. This design enables inference of fibrosis, macrophage activation states, inflammatory signaling, and regeneration directly from RNA-seq data. The framework achieved strong concordance for well-quantified tissue features (e.g., Spearman’s ρ = 0.86 for semi-quantitative fibrosis scoring), showing that latent transcriptomic structure carries sufficient signal to approximate histology-level variation. Different algorithms emerged as best by phenotype, underscoring that expression–phenotype relationships span sparse linear to nonlinear forms and are best addressed by phenotype-tailored models rather than a one-size-fits-all approach.

A major advantage of Seq2Pheno is its capacity to expand phenotypic coverage while enabling cost-effective and efficient characterization of tissue phenotypes that would otherwise require extensive histological analysis. In our large-scale intervention screen of ten perturbations, we observed distinct outcomes: liquid ECM consistently shifted tissues toward an anti-inflammatory, anti-fibrotic, and pro-regenerative state, whereas electrical stimulation and cytokine delivery produced effects that only partially overlapped with those of liquid ECM.

When applied to human trauma biobank RNA-seq data, phenotype imputation recovered biologically coherent correlative relationships among immune, fibrotic, and regeneration-associated tissue-status readouts. Because matched human histology/IHC measurements were not available, this analysis should be interpreted as an indirect biological coherence assessment of Seq2Pheno-imputed phenotypes in an RNA-seq-only clinical biobank setting, rather than as reconstruction of a complete mechanistic regeneration network. Building on these relationships, Seq2Pheno-derived features also supported prediction of multiple organ dysfunction syndrome (MODS), achieving an AUC of 0.81, which demonstrates the potential of retrospective transcriptomes to provide tissue-level readouts informative for clinical outcomes.

Generalization performance of Seq2Pheno was evaluated at three complementary levels. First, Seq2Pheno demonstrated internal predictive generalization through 5-fold cross-validation, in which training and validation samples were mutually exclusive. In each fold, predictions were generated for held-out samples that were not used to train the corresponding model, and performance was assessed by comparing predicted values with experimentally measured histology/IHC phenotypes. This analysis showed that the same 32-dimensional transcriptomic representation supported held-out prediction across eight tissue phenotypes, including fibrosis, macrophage/inflammatory, and regenerative endpoints. Second, Seq2Pheno was applied to a large-scale regenerative intervention screen in which direct histology/IHC measurements were incomplete across sample-marker combinations. This application identified liquid ECM as a consistent suppressor of inflammatory and fibrotic phenotypes, and this treatment-level conclusion was independently supported by Luminex/ELISA protein assays showing reduced TNF-α, IL-33, and MCP-1 and increased IL-10 in liquid ECM–treated wounds. Third, Seq2Pheno was applied to human combat trauma RNA-seq samples using the same standardized preprocessing pipeline, frozen encoder, and phenotype-specific predictors. In this external biobank setting, Seq2Pheno-imputed phenotypes reconstructed biologically coherent immune–fibrosis–regeneration relationships and provided predictive features for MODS classification. Nevertheless, a broad assessment of the generalizability of Seq2Phen is still needed in the future. The human trauma data analysis demonstrates cross-species applicability and biological coherence in an external clinical RNA-seq dataset, but matched human histology/IHC measurements were not available for direct external validation of each imputed phenotype. Therefore, future studies should evaluate Seq2Pheno in independent cohorts with paired transcriptomic and histological/IHC data, including additional tissues, injury types, disease contexts, sex-balanced cohorts, and species. Until such validation is performed, Seq2Pheno predictions should be interpreted most confidently in tissue-injury contexts related to wound healing, inflammation, fibrosis, macrophage activation, and regeneration.

The encoder–decoder architecture was selected to provide a compact, phenotype-independent transcriptomic representation that could be learned from the complete canine RNA-seq cohort and subsequently transferred to RNA-seq-only human samples. This design was particularly important because the canine VML cohort represents a large, multi-year experimental resource with paired RNA-seq and histology/IHC measurements, whereas comparable paired measurements are difficult to obtain in retrospective human biobanks and were unavailable in our human trauma cohort. Unsupervised representation learning has been widely used to extract compact features from high-dimensional data, including biologically informative latent representations of transcriptomic profiles ^16, 17^, and related transcriptomic transfer-learning approaches support the reuse of representations learned from larger reference datasets in new cohorts ^18^. Consistent with this rationale, the encoder-versus-no-encoder analysis showed that the fixed 32-dimensional representation better preserved the heterogeneity of predicted fibrosis states and biologically expected inverse relationships between fibrosis and regeneration when the canine-trained models were applied to human trauma RNA-seq samples (Supplementary Figure S4). We trained the phenotype-prediction framework using the canine data and then applied it to the human trauma RNA-seq samples either using the fixed 32-dimensional encoder representation or using all normalized gene-expression values directly without the encoder–decoder. This analysis directly evaluates the component that is particularly important for our intended application: transfer from the canine training system to human RNA-seq samples. The results support the utility of the encoder-derived representation. With the encoder, the human samples occupied a broad range of predicted fibrosis states, whereas without the encoder the predicted semi-quantitative fibrosis scores were substantially compressed into a narrower interval **(Supplementary Figure S4A–B)**. Moreover, the encoder-based predictions preserved the biologically expected inverse relationship between fibrosis and regeneration. Predicted PAX7 was negatively correlated with predicted semi-quantitative fibrosis score (Spearman’s ρ = −0.615) and predicted α-SMA (ρ = −0.520). In contrast, without the encoder, these relationships changed direction, with Spearman’s ρ = 0.482 and 0.460, respectively (Supplementary Figure S4C–F). Thus, the encoder–decoder was used not simply for dimensionality reduction, but to establish a standardized and transferable transcriptomic feature space for cross-dataset and cross-species phenotype prediction.

The predictive performance of Seq2Pheno varied among tissue phenotypes, likely reflecting differences in their intrinsic relationship with bulk transcriptomic states as well as properties of the experimental measurements. The semi-quantitative fibrosis score represents an integrated tissue state associated with broad and coordinated extracellular-matrix and wound-remodeling programs, which may generate a strong bulk RNA-seq signature and explain its high cross-validated correlation. In contrast, individual IHC endpoints reflect protein abundance, localized cell populations, and spatial tissue organization that are only partially captured by bulk RNA-seq. For example, PAX7-positive regenerative cells may represent a relatively small and spatially restricted population whose signal is diluted within the complete biopsy. Differences in paired sample availability, phenotype range, measurement variability, and post-transcriptional regulation may also contribute. Thus, the variation in performance likely reflects both the intrinsic predictability of each phenotype from bulk RNA-seq and current framework limitations. Seq2Pheno outputs should therefore be interpreted according to phenotype-specific performance, and future integration of larger paired cohorts and cell-type- or spatially resolved data may improve endpoints with more localized biological signals.

Seq2Pheno is implemented as an open-source pipeline built in Snakemake. The autoencoder-derived 32-dimensional representation was used as a compact and reusable transcriptomic feature space for downstream phenotype prediction. Reference-based quantile normalization was selected to reduce global distribution differences across RNA-seq samples and datasets before projection into the frozen encoder. Specifically, each sample is mapped to a fixed rank-wise reference distribution derived from the canine RNA-seq data, aligning global expression distributions while preserving within-sample gene rank order.

Seq2Pheno has limitations. Because it maps bulk RNA-seq to histology-derived scores/values, it does not capture spatial localization of cellular or molecular features. As a result, context-dependent phenomena such as macrophage organization, fibrosis distribution, or regeneration interfaces may be underrepresented. Future integration with spatial transcriptomics, proteomics, or image-informed priors could improve fidelity for phenotypes that critically depend on tissue architecture.

Because the canine training cohort consisted of female animals and the human combat-trauma application cohort consisted of male patients, sex-specific model performance could not be directly evaluated in this study. Future validation in larger, sex-balanced cohorts will be important to assess generalizability across sex and population differences. One important consideration is that Seq2Pheno predictions may be affected by context-specific absolute calibration. The autoencoder and normalization reference were fitted using the canine wound-healing RNA-seq cohort, and therefore predicted values in new datasets may show systematic shifts relative to directly measured histology/IHC values. For this reason, Seq2Pheno outputs are best interpreted as quantitative imputed phenotype scores for comparing samples, treatments, or time points within the same biological and technical context. Direct comparison of absolute predicted values across unrelated datasets, species, sequencing platforms, tissues, or disease contexts should be made cautiously unless matched histology/IHC data are available for external calibration.

Seq2Pheno currently uses a pragmatic cross-species feature strategy in which the input expression matrix is restricted to genes with consistent gene symbols across human, mouse, and canine based on Ensembl annotations. This design was selected to avoid reliance on canine-specific genes and to allow the same fixed preprocessing pipeline, reference-based normalization, frozen encoder, and phenotype-specific predictors to be applied across species. Compared with species-specific models, this cross-species strategy improves portability and enables application to human RNA-seq-only biobank datasets where matched histology/IHC training labels are unavailable. However, species-specific models could retain a larger gene set, capture species-specific regulatory programs, and improve absolute calibration if sufficiently large paired RNA-seq and histology/IHC datasets were available. Future versions of Seq2Pheno should evaluate species-specific models if additional paired datasets become available.

Clinical outcomes were also defined pragmatically in this study. Multiple Organ Dysfunction Syndrome (MODS), a major complication of traumatic injury, is generally defined as the progressive failure of two or more organ systems such that homeostasis cannot be maintained without medical intervention. MODS is commonly assessed using the Sequential Organ Failure Assessment (SOFA) score, which evaluates dysfunction across six systems—respiratory, cardiovascular, renal, hepatic, coagulation, and neurologic—with higher scores indicating greater severity. In our human combat injury cohort (battlefield casualties), a complete SOFA score was not available. Therefore, MODS was operationally defined as the presence of respiratory dysfunction (pneumonia) together with renal dysfunction (acute kidney injury, AKI grade 3). While this definition may not capture the full spectrum of MODS, it reflects clinically severe dysfunction in two critical organ systems and provided a rigorous, objective basis for outcome analysis in this unique and challenging patient population.

Although the eight phenotypes evaluated here represent a small panel, they collectively capture major components of the inflammation–fibrosis–regeneration axis, including inflammatory signaling, macrophage states, fibrotic remodeling, and regenerative activity. Their broader relevance was supported in the human trauma cohort, where Seq2Pheno-imputed phenotypes showed biologically coherent relationships and supported MODS prediction. While the current pretrained models are most applicable to related tissue-injury settings, Seq2Pheno is an extensible framework, and allows users to train custom models for additional phenotypes, tissues, and diseases when matched RNA-seq and quantitative phenotype data are available.

In summary, Seq2Pheno offers a standardized and reproducible framework that links transcriptomes to clinically meaningful tissue phenotypes. Beyond the current study, this approach has the potential to generalize to additional tissues and diseases, enabling more efficient phenotyping and informing future mechanistic and clinical investigations.

## Materials

### Canine volumetric muscle loss (VML) model

The *in vivo* studies described herein were approved by the Institutional Animal Care and Use Committee at the University of Pittsburgh. A VML defect was created in the quadriceps muscles of ten female dogs. Tissue biopsy samples were collected at various intervals from day 1 to 42 following injury. The dogs were prepared for surgery by sedation, shaving of the surgical site, scrubbing with 70% ethyl alcohol, followed by a topical 10% povidone-iodine solution. The induction of surgical plane anesthesia with 2% thiopental sodium, intubation, and maintenance with 1-3% isoflurane. A 10 cm long x 4 cm wide area was defined, and an initial incision point at the greater trochanter that extended to the lateral epicondyle. The subcutaneous tissue was bluntly dissected, and the skin retracted to visualize the biceps femoris. The underlying muscle tissue and fascia were surgically excised to a depth of 2-3 cm. The depth of excision depended upon individual dog anatomy. This procedure results in the removal of between 50-70% of total muscle mass loss. The overlying skin was removed to leave an open wound that mimicked trauma-induced VML in the clinical setting. The upper leg and wound site were covered with sterile dressings and all animals were administered antibiotic prophylaxis for the first 5 days post-surgery (cephalexin, 25 mg/kg) and analgesic every 8-12h for the first 5 days (buprenorphine, 0.002 mg/kg). The overall health of each dog, including temperature, appetite, and activity levels, was monitored daily. The dogs were fed a high-energy, high-protein diet (Advanced Protocol High-Density Canine Diet; PMI Nutrition LLC, Henderson, CO, USA) and provided unlimited access to water. Additional details can be found in a separate report^19^.

### RNA-seq of canine VML biopsy

Total RNAs were isolated from canine biopsies using trizol (ThermoFisher #15596018) and chloroform phase separations followed by the RNeasy mini protocol (Qiagen #74106) with optional on-column Dnase digestion (Qiagen #79254). One hundred nanograms of total RNA were used to prepare sequencing libraries. RNAs were selected using the NEB Next Poly A+ Isolation Kit (NEB #E7490S/L). Poly A+ fractions were eluted, primed, and fragmented for 7 minutes at 85°C. First stand cDNA synthesis was performed using SmartScribe Reverse Transcriptase (Takara Bio USA #639538), and RNA was removed. cDNA fragments were purified with Ampure XP beads (Beckman Coulter #A63881). The 5’ adapter was ligated, and 18 cycles of amplification were performed. These final indexed cDNA libraries were quantified, normalized, multiplexed, and run on the HiSeq 3000 (Illumina, San Diego, CA). The length of RNA-seq reads were ranged from 54 to 167 bp. RNA-seq reads were quantified using RSEM (version: 1.2.3) ^20^, with Bowtie (version: 1.3.1) ^21^ as the underlying aligner. The RSEM reference was from annotated canine protein-coding transcripts based on canFam3. RNA-seq Reads were aligned to the resulting mature transcriptome reference, allowing up to two mismatches. RSEM was then used to estimate gene-level read counts and transcripts per million (TPM), which were used for downstream analyses. The differentially expressed genes (DEGs) analysis was performed by EBSeq ^22^ R package requiring false discovery rate (FDR) < 5% with at least 2-fold changes.

### Histology of Canine Biopsy

Biopsies were collected from the wound at the time of creation and days of interest post injury (3, 7, 10, 14, 21). Biopsy sites were not repeated, as these sites were marked as sites of reinjury and not representative of the initial VML injury response. Sites were at least 0.5 cm away from adjacent biopsy sites and were taken through the full thickness of the wound bed with a 6mm biopsy punch. Tissue for histologic sectioning and immunolabeling was fixed in 10% neutral buffered formalin, embedded in paraffin and later sectioned at 5 μm thickness and affixed to slides. Histologic staining was performed using Masson’s Trichrome by standard protocols for general morphologic analysis and were imaged on a Motic Slide Whole Slide Imager for further analysis.

#### (a) Immunolabeling

Histologic sections were baked at 65 °C for one hour, deparaffinized in xylenes, and rehydrated through graded ethanol washes. Antigen retrieval was performed in citric acid buffer for 20 minutes at 100 °C on a hotplate, followed by 20 min on ice. Slides were rinsed in deionized water for 2 minutes, circled with a hydrophobic barrier pen, and incubated in 3% H₂O₂ (in deionized water) for 10 minutes at room temperature. Permeabilization was carried out with 0.1% Tween-20 in 1× Tris-buffered saline (TBST) for three washes of 5 minutes each. Slides were blocked for 2 hours at room temperature in a blocking buffer containing 5% horse serum, 2% donkey serum, 2% goat serum, 5% bovine serum albumin, 5% fish gelatin, 0.05% Triton X-100, and 0.05% Tween-20 in 1× TBS. Primary antibodies were diluted in blocking buffer and incubated overnight at 4 °C in a humidified chamber. After washing in TBST (3 × 5 minutes) and deionized water (2 minutes), slides were incubated with secondary antibodies in TBST for 30 minutes at room temperature, followed by washes as above. Signal was amplified using Vectastain ABC reagent (Vector, PK-6100) for 30 minutes, then developed in 4% 3,3′-diaminobenzidine (Vector SK-4105) at room temperature for up to 5 minutes. Sections were then rinsed in running water for 2 minutes, counterstained with hematoxylin QS for an additional 2 minutes, and dehydrated through graded ethanol and xylenes before mounting with Permount (Fisher, SP15-500) and coverslipping. For S100A8/A9 (MAC387) and Pax7 labeling, an additional antigen retrieval step was performed: incubation in 1:10,000 protease (Sigma-Aldrich, P5147) in deionized water for 10 minutes at 37 °C in a humidified chamber, immediately following the H₂O₂ treatment. Antibodies used and their dilutions are shown in **Supplementary Table S4**.

#### (b) Quantification of the staining or immunolabeling positive cells and via QuPath

QuPath, an open-source digital pathology image analysis software, was used to quantify immunolabeling and fibrosis in whole-slide images. For immunolabeling, QuPath’s positive cell detection algorithm was optimized for each antibody stain to identify positively labeled cells based on stain-intensity thresholds. To minimize user input and improve consistency, detection parameters were kept the same within each antibody/staining batch, with threshold values adjusted when necessary to optimize detection of positively stained cells and minimize false-positive detection. Analysis was limited to the top 6 mm of the tissue section, representing the wound bed and corresponding to the tissue region evaluated by other analyses. IHC density was defined as the number of positively stained cells per mm². A representative example of the QuPath positive cell detection workflow for MAC387 immunolabeling is shown in **Supplementary Figure S1**. For Masson’s trichrome-stained tissue sections, healthy muscle and granulation/scar tissue regions were initially demarcated. Tissue classifiers were then optimized in QuPath to quantify dark blue mature collagenous tissue within the annotated regions of interest. The percentage of fibrosis was calculated based on the collagen-positive area within the region of interest. In addition, fibrotic progression was evaluated using a semi-quantitative fibrosis score assigned by a trained investigator blinded to treatment group. An example of the scoring scale is shown in **Figure 1B**.

### Human trauma biobank RNA-seq samples

Human trauma (combat injury) muscle biopsy samples were obtained at Walter Reed National Military Medical Center. During surgery, after wound debridement and washout with 9–12 liters of saline (depending on wound size), approximately 1 cm³ (∼1 g) of viable, non-necrotic muscle tissue was collected from the central area of each wound. Biopsies were preserved in RNAlater and stored at −80 °C until processing. In total, 66 wound tissue samples representing different post-injury days were collected from 18 military patients. To extract RNA, 25–30 mg of tissue was homogenized in a sterile RNase- and DNase-free Eppendorf tube containing 300 μL lysis buffer (RNeasy Mini Kit, Qiagen, Hilden, Germany). Total RNA was isolated using the RNeasy Mini Kit (Qiagen, Hilden, Germany) according to the manufacturer’s instructions. RNA yield was determined using a NanoDrop ND-8000 spectrophotometer (Thermo Fisher Scientific, Waltham, United States). Quality and integrity of total RNA was further assessed using an Agilent 2100 Bioanalyzer (Agilent Technologies, Santa Clara, United States). Stranded total RNA libraries samples were prepared and sequenced using the NextSeq 500 platform (Illumina, San Diego, United States). RNA-seq reads were quantified using RSEM (version: 1.2.3) ^20^, with Bowtie (version: 1.3.1) ^21^ as the underlying aligner. The RSEM reference was from annotated human protein-coding transcripts based on GRCh38. Reads were aligned to the resulting mature transcriptome reference, allowing up to two mismatches. RSEM was then used to estimate gene-level read counts and Transcripts Per Million (TPM) values for downstream Seq2Pheno analysis.

Multiple Organ Dysfunction Syndrome (MODS), a major complication of traumatic injury, is generally defined as the progressive failure of two or more organ systems such that homeostasis cannot be maintained without medical intervention. MODS is commonly assessed using the Sequential Organ Failure Assessment (SOFA) score, which evaluates dysfunction across six systems—respiratory, cardiovascular, renal, hepatic, coagulation, and neurologic— with higher scores indicating greater severity. In our human combat injury cohort (battlefield casualties), a complete SOFA score was not available. Therefore, MODS was defined operationally as the presence of respiratory dysfunction (pneumonia) together with renal dysfunction (acute kidney injury, AKI grade 3).

### Canine wound healing perturbation assay

#### (a) 3D Printed Hydrogel treatment (3D-ECM)

Canines treated with 3D printed hydrogel had a 3D image of the wound generated from the post-surgery CT scan which was used for freeform reversible embedding of suspended hydrogels (FRESH) 3D bioprinting. A bioink consisting of a 1:1 mixture of 35 mg/ml purified collagen type I and 20 mg/ml of pepsin digested Extracellular Matrix derived from porcine Urinary Bladder (ECM-UBM) was used to print a patch as described in a separate report ^23^. The following day (day 1 post-op) the canine was re-anesthetized while the patch was placed over the wound and bandaged. Biopsies were collected on selected post-op days and at necropsy.

#### (b) Liquid Hydrogel treatment (ECM-1x, ECM-3x and ECM-5x)

ECM hydrogels were prepared from decellularized porcine urinary bladder as previously described^23^. Briefly, urinary bladders were rinsed with deionized water, frozen, thawed, and inflated with intraluminal water pressure. Excess adipose and connective tissue were removed, and the bladders, dissected into rectangular sheets, were mechanically delaminated to retain the urothelial basement membrane and tunica propria. The tissue was decellularized and depyrogenated in 0.1% peracetic acid/4% ethanol for 2 h at room temperature on a shaker, then rinsed in PBS and deionized water to achieve neutral pH. The material was frozen, lyophilized, and ground with a #60 mesh screen using a Wiley Mill. The powdered material was digested in 1 mg/mL pepsin (Sigma, St. Louis, MO) in 0.01N HCl under continuous stirring for 48 h at room temperature, followed by lyophilization and refrigerated storage for future use. Prior to use, the powdered ECM material was reconstituted in sterile water, buffered with 10X PBS, and neutralized with 0.10N NaOH to a final concentration of 20 ml of 20 mg/mL. At the time of each treatment, animals in the ECM hydrogel group received a single application (1x) of 20 mL hydrogel directly into the wound bed under anesthesia. The initial treatment was given immediately following surgical defect creation and hemostasis. The hydrogel was allowed to gel in situ for a minimum of 30 minutes before wound bandaging. Additional doses were also performed on days 3 and 7 (3x) and days 10 and 14 (5x). Biopsies were collected on selected post-op days, prior to hydrogel application and at necropsy.

#### (c) hIL-10 Cell Factory (IL10-delivery)

Canines treated with Cell Factories had patches placed on the wound for over 10 hours during anesthesia on either day 1 or 3 post-op. Patches were fabricated by molding PDMS (SYLGARD^TM^ 184, DOW #206657) to the patch shape with hollow channels. These patches were then sterilized with UV and ethanol treatment. Then, in a sterile environment, the channels in the PDMS were filled with a mixture of filter-sterilized-alginate (0.8% w/v saline solution with 1.4% w/v SLG20 powder, Pronova, #4202001) and engineered ARPE-19 cells and subsequently crosslinked in a bath of 2.7 mM CaCl_2_ for 10 minutes. Each patch contained Cell Factories constitutively producing human IL-10 (hIL-10). Following removal of the patches the canines were euthanized and biopsies collected from under each Cell Factory location.

#### (d) EMG-E-stim Therapy (E-stim)

Canines received EMG-guided electrical stimulation (E-stim) therapy on Days 0, 3, 7, 10, and 14, totaling five sessions across successive timepoints using custom-designed topical arrays. Monophasic anodic waveforms were delivered using the The Grass S48 stimulator (AM Systems). During EMG acquisition, incremental voltage stimulation was delivered (pulse duration: 0.2 ms, inter-pulse delay: 0.01 ms, stimulation frequency: 0.4 pps, increasing in 1 V steps starting at 1 V). If no visible muscle contraction was observed by 40 V, electrode positioning was adjusted. The lowest voltage that produced a visible contraction was recorded as the threshold voltage (TV). Stimulation intensities for evoked EMG ranged from 0.5×TV (minimum) to 10×TV (maximum) in 0.5×TV increments (e.g., for a TV of 8 V, intensities spanned 4 V to 80 V in 4 V steps), with 10 pulses delivered at each intensity. Following each EMG recording session and while the animal remained under anesthesia, therapeutic ES was administered (pulse duration: 1 ms, frequency: 20 Hz, duty cycle: 1 seconds on and 1 seconds off [50%]) for 30 minutes (Day 0) or 1 hour (Days 3, 7, 10, 14). Stimulation began at TV and was adjusted upward as needed to maintain visible contractions. Muscle biopsies were collected on designated post-operative days after E-stim therapy and again at necropsy. To minimize disruption of the regenerating muscle mass, biopsies were taken from wound margins during interim timepoints, while at necropsy samples were obtained across the entire wound region.

#### (e) Liquid Hydrogel + IDT-1 (x3)

Canines treated with liquid hydrogel + IDT-1 received 20 ml of a 20 mg/ml of neutralized pepsin digested ECM-UBM hydrogel solution supplemented with 5 mg IDT-1 (#28992, Cell Signaling Technology) applied over the wound immediately post-op and on days 3 and 7. Hydrogel was applied while the canine was anesthetized and allowed to set for thirty minutes then bandaged. Biopsies were collected on selected post-op days, prior to hydrogel application and at necropsy.

#### (f) Liquid Hydrogel + cHGF (x3)

Canines treated with liquid hydrogel + canine HGF (cHGF) received 20 ml of a 20 mg/ml of neutralized pepsin digested ECM-UBM hydrogel solution supplemented with 160 ug carrier-free cHGF (#3386-HG-025/CF, Biotechne) applied over the wound immediately post-op and on days 3 and 7. Hydrogel was applied while the canine was anesthetized and allowed to set for thirty minutes then bandaged. Biopsies were collected on selected post-op days, prior to hydrogel application and at necropsy.

#### (g) Liquid Hydrogel (x5) + E-stim (x6)

Canines treated with liquid hydrogel and E-stim therapy underwent baseline EMG recording of the muscle following skin removal to expose the muscle tissue but prior to defect creation. EMG and E-stim therapy, using custom-built topical arrays, was performed as described in **(d)**. Following the initial therapy session (day 0) each canine received 20 ml of a 20 mg/ml neutralized pepsin digested ECM-UBM hydrogel solution applied over the wound which was allowed to set for 30 minutes then bandaged. Canines were re-anesthetized and subjected to additional EMG and E-stim therapy followed by application of ECM-UBM hydrogel as described above on days 3, 7, 9 or 10 and 14 for a total of 5 hydrogel applications. A final and sixth EMG and E-stim therapy session was performed on day 17 post-op as described. Just prior to euthanasia, EMG recordings were taken but no therapy session was performed. Biopsies were collected on selected post-op days following E-stim therapy and at necropsy. Biopsies were taken from the edges of the wound to avoid disrupting the main muscle mass undergoing therapy, except at necropsy at which time they were collected throughout the wound area.

#### (h) REPAIR Patch (Liquid Hydrogel (x3) + E-stim (x2) + cIL10 Cell Factory (x2))

Canines treated with the full REPAIR Patch received 20 ml of a 20 mg/ml neutralized pepsin digested ECM-UBM hydrogel solution applied over the wound immediately following defect creation and allowed 30 minutes to set. On days 3 and 7 post-op following re-anesthesia a custom-built REPAIR patch was placed on the wound. This REPAIR patch provided 1) EMG and E-stim therapy for 1 hour with a 1 minute on, 1 minute off sequence at sub-visual twitch voltages adjusted for each individual canine, and 2) delivery of cIL-10 from the PDMS-alginate embedded Cell Factories constitutively producing canine IL-10 (cIL-10). Following therapy, the REPAIR Patch was removed, and 20 ml of a 20 mg/ml neutralized pepsin digested ECM-UBM hydrogel solution was applied over the wound which was allowed to set for 30 minutes then bandaged. Biopsies were collected on selected post-op days and at necropsy.

### Statistical analysis of treatment effects

For each treatment outcome variable (tissue phenotypes, consisting of directly measured markers (IBA-1, MAC387, TNF-α, CD163, PAX7, α-SMA, semi-quantitative fibrosis score, and percentage fibrosis in the wound transition zone) and Seq2Pheno-imputed phenotypes when direct measurements were not available, treatment effects were evaluated relative to the untreated control (Default) using generalized additive models (GAMs) implemented in the *mgcv*package in R. This framework allowed consistent statistical evaluation across both experimentally observed and computationally inferred tissue phenotypes.

For each comparison between Default and a given treatment group, the analysis was restricted to the range of post-injury days where both groups had overlapping observations. Models were specified as:

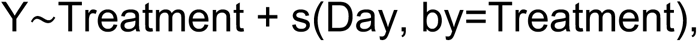

where *Y* is the treatment outcome variable (tissue phenotype), *Treatment* is a categorical factor (Default vs. treatment), and *s(Day, by=Treatment)* is a smooth function of post-injury day fit separately for each group using thin-plate regression splines with basis dimension *k* = 3. From each fitted model, the parametric coefficient corresponding to the treatment indicator (treatment vs. Default) was extracted, and the associated *t*-test p-value was derived from the parametric coefficients table of the fitted GAM model. Significant effects were classified as upregulated when the coefficient estimate was positive with *p* < 0.05, downregulated when negative with *p* < 0.05, and not significant when *p* ≥ 0.05.

### Independent validate the anti-inflammation and anti-fibrosis roles of liquid ECM via Luminex™ and ELISA

To validate the anti-inflammatory and anti-fibrotic effects of liquid ECM at the protein level, we performed a separate cytokine/chemokine assay on wound biopsy samples. Pro-inflammatory mediators TNF-α and MCP-1, along with the anti-inflammatory cytokine IL-10, were quantified using a Luminex™ 100 IS system (Luminex, Austin, TX) with a canine-specific Luminex™ multiplex bead set (Millipore). The pro-fibrotic cytokine IL-33 was measured by enzyme-linked immunosorbent assay (ELISA; CusaBio).

### Seq2Pheno model

#### 1. RNA-seq counts preprocessing

RNA-seq count matrices were processed through a multi-step normalization pipeline prior to modeling. To enable cross-species applications, analyses were restricted to a common set of genes with consistent gene names across human, mouse, and canine, as defined by Ensembl annotation. Mitochondrial transcripts were excluded to minimize technical bias. Expression values were first converted to counts per million (CPM) and then normalized using a reference-based quantile normalization^24^ strategy. The reference distribution was derived from all 751 RNA-seq samples: for each sample, CPM values were sorted in descending order, and values at each rank position were averaged across all samples to produce a rank-wise reference CPM distribution. This distribution was fixed and applied to all samples, and is consistently used in Seq2Pheno such that any new run of the pipeline applies the same reference baseline. This ensures reproducibility and stability across datasets and species. For each sample, CPM values were mapped to this reference by replacing the expression value at each rank position with the corresponding reference CPM. This procedure aligned the global distribution of expression values across all samples while preserving within-sample gene rank order. The normalized values were further transformed as log_10_(CPM + 1) to stabilize variance and reduce the disproportionate influence of highly expressed transcripts^25^. Genes with consistently low expression (mean normalized CPM < 1 across all samples) were removed, and quality-control checks excluded samples with poor coverage (fewer than 5,000 genes with CPM ≥ 1) or outlier distributions. The resulting log-transformed, normalized expression matrix was used for latent feature extraction.

#### 2. Latent feature representation

Seq2Pheno employed an autoencoder neural network^17^ to reduce transcriptomic dimensionality and capture biologically informative patterns. The encoder consisted of three fully connected layers (1024 → 256 → 32), compressing each input into a 32-dimensional latent embedding, while a symmetric decoder (32 → 256 → 1024) reconstructed the input to preserve global variance structure. The autoencoder was trained using all 751 RNA-seq samples, establishing a fixed latent feature space. Once trained, the encoder weights were frozen and consistently used across Seq2Pheno applications. For any new dataset or sample, normalized RNA-seq counts are projected into this pre-compiled 32-dimensional latent space, ensuring that the feature representation remains identical regardless of when or where Seq2Pheno is applied. Together with the fixed rank-wise reference distribution used for normalization, this design guarantees that both preprocessing and feature extraction are standardized, ensuring reproducibility across runs and stability when applying Seq2Pheno across datasets, conditions, and species. Importantly, the 32 latent features were not interpreted as individual phenotype-specific biomarkers. Rather, they were used as a fixed transcriptome-wide feature representation. For each histology/IHC endpoint, the complete 32-dimensional latent vector was used as input to a phenotype-specific regression model, and predictive performance was evaluated by cross-validated agreement between predicted and observed phenotype values.

#### 3. Machine learning models and model selection

Seq2Pheno evaluated six regression algorithms to predict histological and immunohistochemical (IHC) phenotypes from the 32 latent features. The IHC markers and histological measurements served as experimentally measured phenotype labels, whereas model inputs were the full transcriptome-derived 32 latent features; individual marker-gene expression values were not used as direct phenotype predictors. Models were implemented in scikit-learn (v1.2.2) and TensorFlow/Keras (v2.15). A diverse set of models was tested because different phenotypes may exhibit distinct data distributions and underlying relationships with transcriptomic features. For each phenotype, the final Seq2Pheno predictor was determined solely by cross-validated performance.

• **Random Forest Regression (RF)**: An ensemble of 100 decision trees (n_estimators=100). RF captures complex nonlinear relationships and interactions between features, and is robust to noise and outliers^26^.

• **Gradient Boosting Regression (GBR)**: An ensemble of 100 sequentially built decision trees (n_estimators=100), where each tree corrects the errors of the previous one^27^. GBR can uncover subtle distributed effects across many features, which may be important when phenotypes are influenced by numerous weak signals.

• **Support Vector Regression (SVR)**: A kernel-based method using the radial basis function (RBF) kernel (C=1.0, epsilon=0.1, gamma=scale)^28^. SVR models nonlinear relationships within a margin of tolerance, making it suitable for phenotypes with complex but smooth expression–phenotype mappings.

• **Ridge Regression**: A linear regression model with L2 penalty (α=1.0)^29^. Ridge provides a linear baseline by shrinking regression coefficients to mitigate overfitting, testing whether phenotypes can be explained by additive linear effects of latent features.

• **Lasso Regression**: A linear regression model with L1 penalty (α=1.0)^30^. Lasso drives some coefficients to zero, performing feature selection. This highlights a sparse subset of latent features most strongly predictive of phenotype variation, which can enhance biological interpretability.

• **Neural Network (NN)**: A fully connected feed-forward network with three hidden layers (128, 64, 32 units) and ReLU activations. Regularization included L2 kernel penalty (λ=0.001) and dropout (0.3). The model was trained with the Adam optimizer ^31^ (learning rate = 0.001), mean squared error loss, batch size = 16, and up to 200 epochs with early stopping. Neural networks are highly flexible and can capture nonlinear and interactive effects that simpler models may miss.

All models were trained and evaluated using 5-fold cross-validation. For each fold, 80% of paired RNA-seq and phenotype data were used for training and 20% for validation. Performance was quantified by Spearman’s rank correlation coefficient (ρ) to measure concordance between predicted and observed values, and by root mean squared error (RMSE) to capture absolute prediction error. Cross-validated predictions were aggregated across folds, and the model achieving the highest mean Spearman correlation was selected as the final Seq2Pheno predictor for each phenotype. Model choice was therefore phenotype-specific and determined solely by data-driven performance, reflecting the distribution and complexity of the training data rather than any predefined preference.

#### 4. Hyperparameter selection and sensitivity analysis

Initial hyperparameters for the regression models were selected a priori using standard/default or commonly used settings in scikit-learn and TensorFlow/Keras. This strategy was chosen to maintain a consistent and reproducible comparison across model families and to reduce the risk of overfitting, particularly because the number of paired RNA-seq and histology/IHC samples varied substantially across phenotype endpoints. To evaluate whether model performance depended on a single parameter setting, we performed an additional hyperparameter sensitivity analysis for each regression family and phenotype. Representative parameter ranges were tested for Random Forest, Gradient Boosting, Support Vector Regression, Ridge Regression, Lasso Regression, and Neural Network models while keeping the same 5-fold cross-validation procedure, fixed 32-dimensional latent representation, and Spearman’s rank correlation-based evaluation metric. For each model and phenotype, the minimum and maximum cross-validated Spearman’s ρ values across tested parameter settings, together with the corresponding parameter-to-performance mappings, are reported in **Supplementary Table S1**. This analysis was intended to assess robustness to reasonable parameter variation rather than to perform exhaustive hyperparameter optimization.

#### 5. Final model training and applications

After cross-validation (5-fold) and model selection, the best-performing algorithm for each phenotype was retrained on the entire dataset to establish the final Seq2Pheno predictors. These trained models, together with the fixed preprocessing pipeline and latent feature encoder, constitute the Seq2Pheno tool. For new applications, such as RNA-seq from human trauma patient biopsies, Seq2Pheno applies the same standardized preprocessing (fixed reference-based quantile normalization and log-transformation) and projects data into the pre-compiled 32-dimensional latent space. The appropriate phenotype-specific predictor is then applied to impute histological and IHC phenotypes. This design ensures that Seq2Pheno can be robustly extended across datasets, species, and experimental contexts. Seq2Pheno is made publicly available as an open-source tool, enabling other researchers to apply the same standardized workflow for transcriptome-to-phenotype prediction.

#### 6. Seq2Pheno pipeline

*Seq2Pheno* is implemented in Python3 and Snakemake^32^. Seq2Pheno can be executed on both CPU and GPU environments, with GPU acceleration optimized for NVIDIA CUDA-enabled GPUs using TensorFlow framework. This design ensures efficient performance across local workstations, high-performance clusters, and cloud platforms, while maintaining portability through conda-based environment management. The Seq2Pheno user manual can be found in **Supplementary File 1**.

### MODS prediction from Seq2Pheno-derived phenotypes

We trained binary classifiers to predict multiple organ dysfunction syndrome (MODS) using four Seq2Pheno-imputed phenotypes (semi-quantitative fibrosis score, transition-zone fibrosis percentage, α-SMA, and CD163) as predictors. Models included logistic regression, random forest, gradient boosting, AdaBoost, support vector machine, k-nearest neighbors, Gaussian naïve Bayes, and a feed-forward neural network (16–8–1 units; ReLU; Adam optimizer). Five-fold stratified cross-validation was used throughout, meaning that each fold preserved the proportion of MODS and non-MODS cases observed in the full cohort. This ensures that every training and test split reflects the underlying class balance, avoiding folds with very few positive cases. To mitigate imbalance, synthetic minority oversampling (SMOTE) was applied to the training split for classical models, while the neural network used class weights.

### Gene Ontology and Transcription Factor Enrichment Analysis

Gene Ontology (GO) enrichment analysis was performed for liquid ECM–induced differentially expressed genes (DEGs) using the clusterProfiler R package (v4.16.0) ^33^. The background gene set was defined as all genes included in the gene annotation file used for this study. P-values were adjusted using the Benjamini–Hochberg (BH) method, and GO terms with an adjusted p-value, or false discovery rate (FDR), < 0.05 were considered significantly enriched. For each time point, the top five enriched biological processes were visualized using Circos plots generated with the circlize R package ^34^.

Transcription factor (TF) enrichment analysis was conducted in R using ChIP-X Enrichment Analysis version 3 (ChEA3) ^35^ with the ENCODE ChIP-seq library. DEGs from each time point were analyzed separately. P-values were adjusted using the BH method, and TFs with an adjusted p-value (FDR) < 0.05 were considered significantly enriched.

### Study population and covariates

The canine VML training cohort was generated in a controlled preclinical setting using ten female dogs. Because all animals were female, sex was controlled by study design and was not included as a covariate. The major experimental variables in this cohort were post-injury day and treatment condition.

The human trauma biobank cohort consisted of 66 wound biopsy RNA-seq samples collected from 18 male military patients with combat-related traumatic injuries. This cohort was used as an external application dataset for Seq2Pheno-based phenotype imputation rather than for retraining the primary phenotype-prediction models. Because sex did not vary within the human cohort, sex was not included as a covariate in the human analyses. Available clinical variables, including post-injury day, wound size, and MODS status, were evaluated in relation to Seq2Pheno-imputed phenotypes.

To reduce technical variation across datasets, all RNA-seq samples were processed through the same standardized Seq2Pheno workflow, including CPM normalization, fixed reference-based quantile normalization, log transformation, filtering to shared genes, and projection into a fixed latent feature space using a frozen encoder.

## Data Availability

**RNA-seq data:** Of the 751 canine muscle RNA-seq datasets, 77 were from our prior study ^6^ and are available in GEO under accession GSE242973. The remaining 674 RNA-seq data has been deposited in GEO with accession: GSE314902.

Reviewers’ link for GSE314902: https://www.ncbi.nlm.nih.gov/geo/query/acc.cgi?acc=GSE314902

Token: sruhuakwbxijdyt

## Code Availability

The source code, trained models, and associated files for Seq2Pheno are freely available through Zenodo at https://zenodo.org/records/22098399 (DOI: 10.5281/zenodo.22098399). The Seq2Pheno is also available through the Seq2Pheno GitHub repository at https://github.com/pjiang1105/Seq2Pheno.

## Acknowledgments

This work was supported by Defense Advanced Research Projects Agency (DARPA) (AWD00001593 to P.J.).

## Author contributions

P.J. conceived the study, developed the methodology and software, performed the formal analysis, prepared the visualizations, and wrote the original draft. P.J., A.P., Q.L., C.J., Sh.B., M.K., R.Z., J.Y., S.G., C.S., R.G., V.A., R.C., and S.J. contributed to the investigation. P.J., R.Z., and S.J. performed validation. P.J., Ma.R., B.B., R.Z., S.S., E.G., Mi.R., F.L., S.J., and St.B. provided resources. G.S., Sh.B., and R.Z. curated the data. P.J., B.B., I.C.-K., O.V., S.S., and St.B. supervised the research and acquired funding. P.J., B.B., I.C.-K., O.V., S.S., S.J., and St.B. administered the project. P.J., B.B., Sh.B., R.Z., S.G., C.S., S.S., F.L., and S.J. reviewed and edited the manuscript.

## Ethical statement

The animal protocols were approved by the Institutional Animal Care and Use Committee (IACUC) through the Animal Research Protection Office (https://www.iacuc.pitt.edu/about). We hold AAALAC certification, possess Animal Welfare Assurance through OLAW (D16-00118 (A3187-01)), and are approved by the USDA (Certificate No. 23-R-0016, Customer No. 289). Our work with canines was governed by both the Welfare Assurance and USDA regulations. Dr. Deborah L. Chapman is the Chair of the animal protocol committee. The reviewers of any individual protocol are anonymous.

## List of Supplementary Data

### Supplementary Tables

**Supplementary Table S1:** Hyperparameter sensitivity analysis of Seq2Pheno regression models. For each histology/IHC phenotype and regression model, representative hyperparameter settings were evaluated using the same 5-fold cross-validation framework used in the analysis. Rho_Min and Rho_Max indicate the minimum and maximum cross-validated Spearman’s rank correlation coefficients across tested parameter settings. Parameter_to_Performance_Rho lists each tested parameter configuration and the corresponding Spearman’s ρ. The analysis was used to evaluate robustness of model performance to reasonable parameter variation.

**Supplementary Table S2:** Tissue phenotypes perturbed by each intervention relative to the untreated control. Columns include Tissue phenotype, Intervention, and Time window (days), followed by the corresponding p-value, Change direction (Upregulated or Downregulated), and Significance classification (Significant or Not Significant).

**Supplementary Table S3:** GO enrichment analysis for liquid ECM induced differentially expressed genes.

**Supplementary Table S4:** Characteristics and dilutions of primary and secondary antibodies used.

| **Antigen (Primary)** | **Host** | **Clonality** | **Company** | **Catalog #** | **Primary Dilution** | **Secondary Dilution** |
|---|---|---|---|---|---|---|
| IBA-1 | Rabbit | Polyclonal | Novus | NBP2-19019 | 1:3,000 | 1:1,000 |
| αSMA | Rabbit | Polyclonal | Abcam | ab5694 | 1:1,000 | 1:1,000 |
| CD163 | Mouse | Monoclonal | Novus | NBP110-40686 | 1:3,000 | 1:1,000 |
| S100A8/9 (MAC387) | Mouse | Monoclonal | Novus | NBP2-45295 | 1:200 | 1:2,000 |
| Pax7 | Mouse | Monoclonal | Novus | NBP2-34706 | 1:75 | 1:1,000 |
| **Antigen (Secondary)** | **Host** | **Company** | **Catalog #** |  |  |  |
| Anti-Rabbit IgG | Goat | Vector | BA-1000 |  |  |  |
| Anti-Mouse IgG | Horse | Vector | BA-2000 |  |  |  |

### Supplementary Files

**Supplementary File 1**: User manual of Seq2Pheno tool.

### Supplementary Figures

**Supplementary Figure S1:**
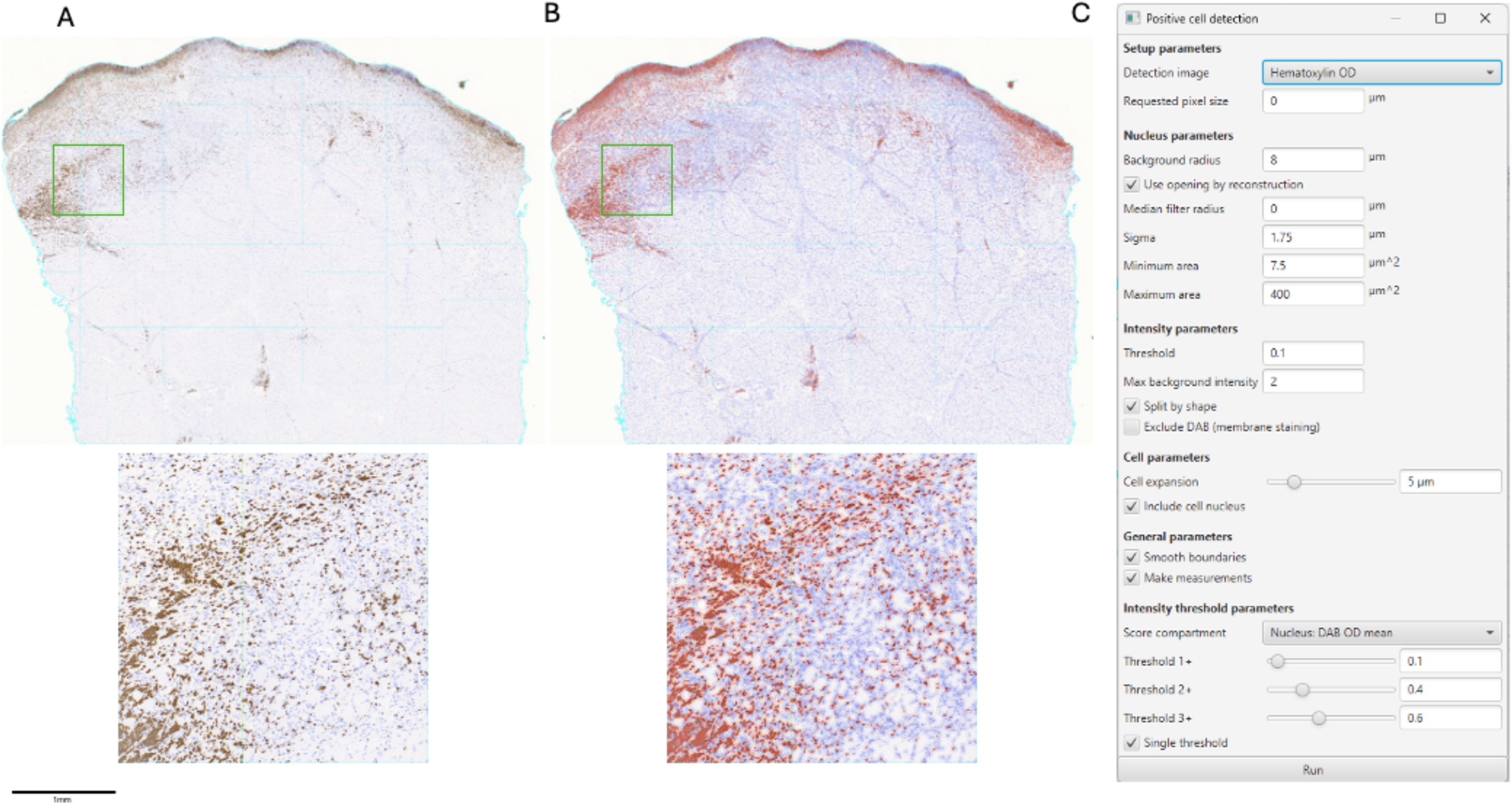
QuPath-based detection of MAC387-positive cells. (A) Representative MAC387 immunolabeling with hematoxylin counterstain within the top 6 mm of the wound bed at 7 days post-injury following one application of ECM hydrogel. Scale bar = 1 mm. (B) Automated QuPath detection of MAC387-positive cells in the image shown in (A). Positively labeled cells are highlighted in red, and negative cells are highlighted in blue. (C) Representative QuPath parameter settings used for MAC387-positive cell detection.

**Supplementary Figure S2:**
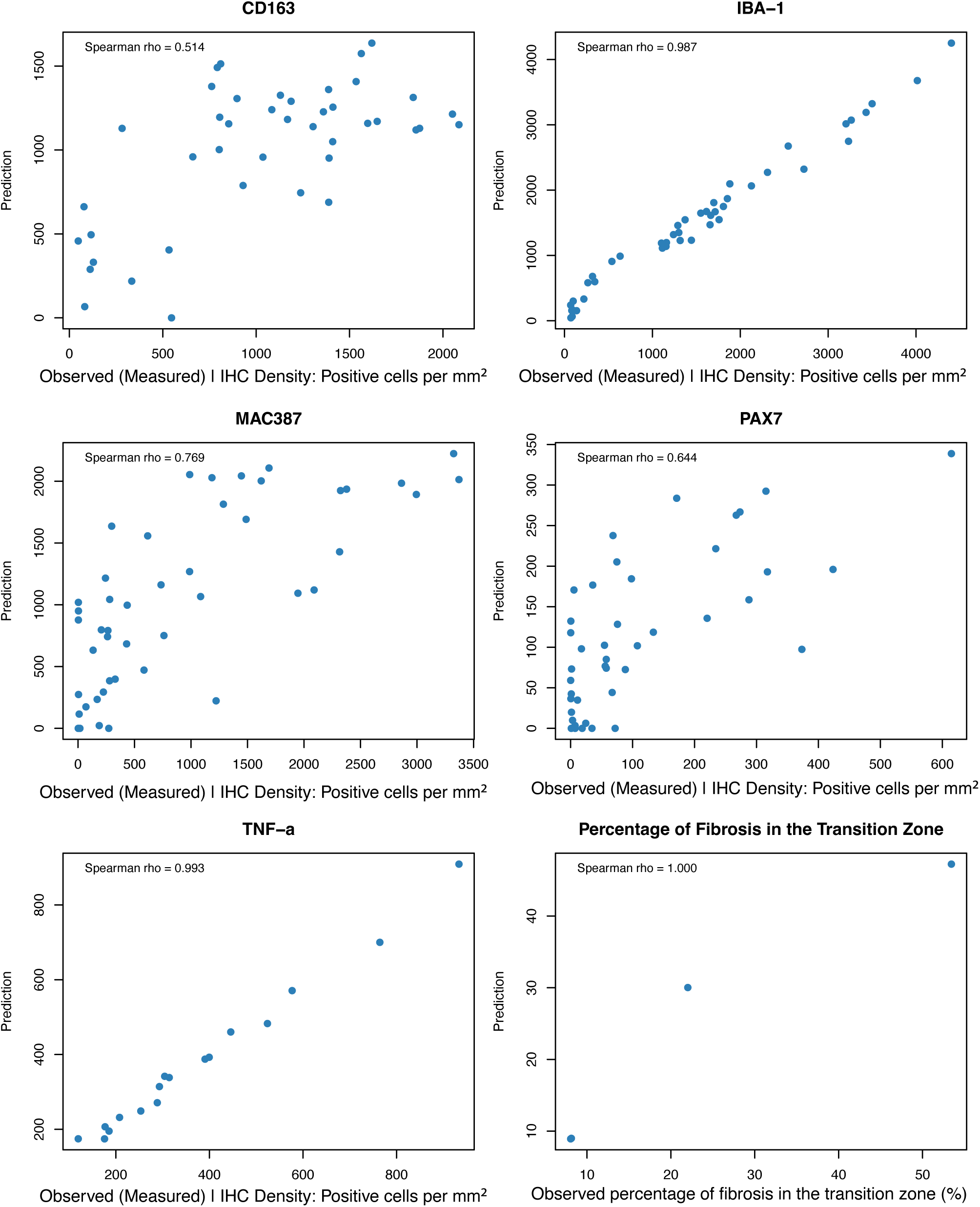
Measured versus Seq2Pheno-predicted phenotypes in liquid ECM–treated wounds. Scatter plots show the agreement between observed Histology/IHC-derived measurements and Seq2Pheno-predicted values in wounds treated with porcine urinary bladder matrix-derived extracellular matrix (ECM-UBM; liquid ECM treatment). ECM-UBM–treated samples receiving different numbers of applications over the wound-healing period were pooled and are shown as a single liquid ECM-treated group; application number was not treated as dose and is not separately labeled in the plots. Each point represents one sample with paired observed and predicted values. Spearman’s rank correlation coefficient is shown in each panel. Across evaluable liquid ECM-treated phenotypes, observed and predicted values showed positive concordance, with Spearman’s ρ ranging from 0.514 to 1.000. IHC-based phenotypes are reported as positive cells per mm², and fibrosis in the transition zone is reported as percentage fibrotic area. Semi-quantitative fibrosis score was not included because sufficient paired liquid ECM-treated samples were not available for this phenotype.

**Supplementary Figure S3:**
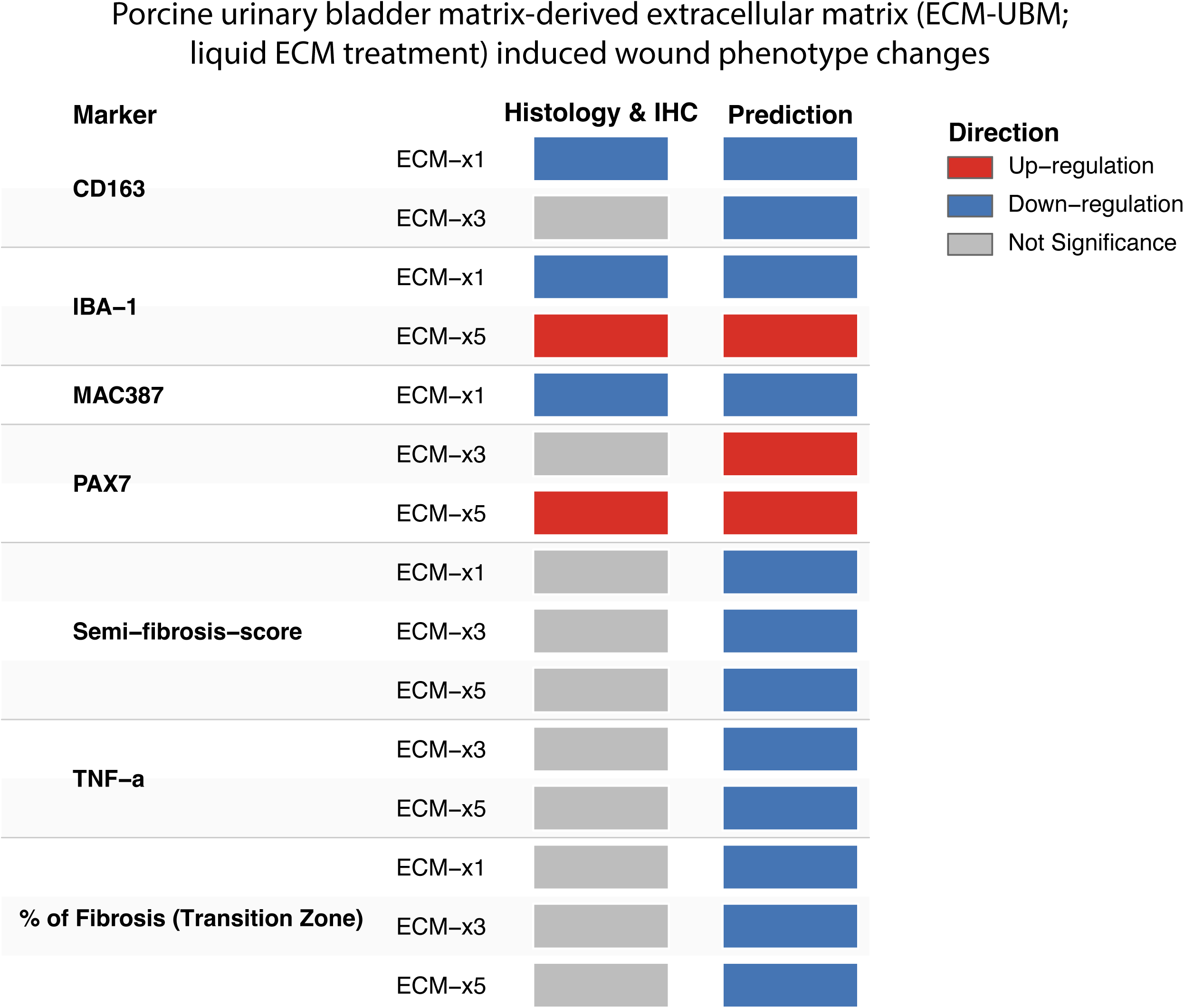
Seq2Pheno prediction increases statistical coverage for evaluating liquid ECM treatment effects. Heatmap comparing significant wound phenotype changes detected from directly measured Histology/IHC values with those inferred from Seq2Pheno-predicted phenotypes for porcine urinary bladder matrix-derived extracellular matrix (ECM-UBM; liquid ECM treatment). Liquid ECM was selected as a biologically validated benchmark treatment because its effects were independently supported by protein-level assays, including Luminex and ELISA. ECM-x1, ECM-x3, and ECM-x5 denote the number of ECM-UBM applications across the wound-healing time course, not different ECM doses or concentrations. Treatment effects were evaluated relative to untreated control wounds using generalized additive models that accounted for post-injury day. For each phenotype–treatment comparison, the treatment coefficient and associated p-value were used to classify the phenotype as significantly increased when the coefficient was positive with p < 0.05, significantly decreased when the coefficient was negative with p < 0.05, or not significant when p ≥ 0.05. Red indicates a significant increase, blue indicates a significant decrease, and gray indicates no significant change. The Histology/IHC panel reflects direct measurements available for a limited subset of samples, whereas the Prediction panel uses RNA-seq-derived Seq2Pheno estimates to evaluate the same phenotypes across broader sample and time-point coverage. Thus, predicted phenotypes provide added value by increasing statistical coverage and power for detecting liquid ECM-associated changes in immune, regenerative, and fibrotic tissue responses. Predicted phenotypes should be interpreted as model-inferred relative trends that complement, rather than replace, direct Histology/IHC measurements.

**Supplementary Figure S4.**
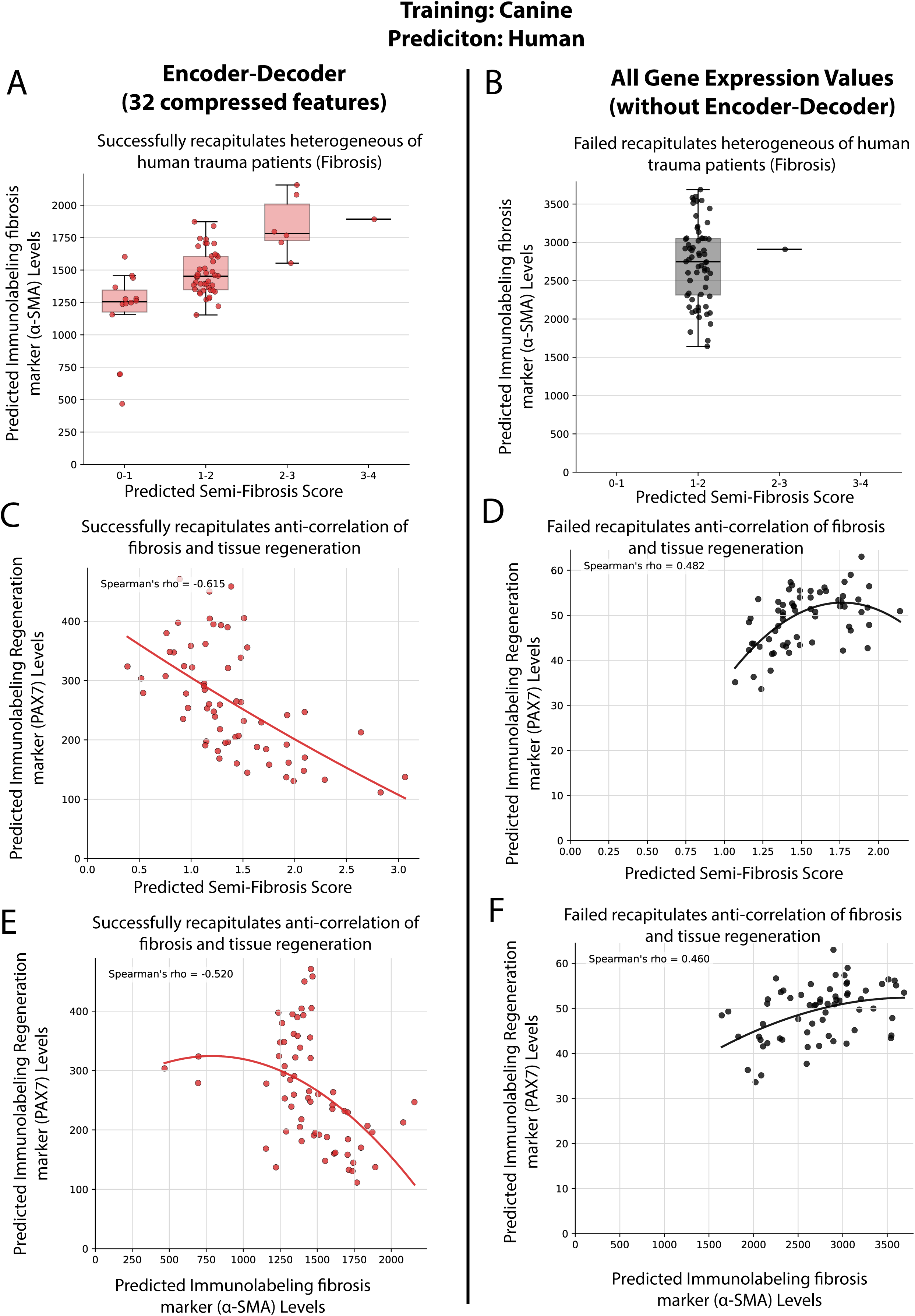
Contribution of the encoder–decoder representation to cross-species application of Seq2Pheno. Seq2Pheno models were trained using canine wound-healing data and applied without retraining to human trauma RNA-seq samples. Panels A, C, and E show predictions generated using the fixed 32-dimensional encoder–decoder representation, whereas panels B, D, and F show the corresponding analyses using all normalized shared gene-expression values without the encoder–decoder. **(A, B)** Predicted α-SMA IHC density across intervals of the predicted semi-quantitative fibrosis score. The encoder-based representation distributed human samples across a broader range of predicted fibrosis states, whereas the no-encoder analysis concentrated most samples within a narrower score interval. **(C, D)** Relationship between predicted PAX7 IHC density and predicted semi-quantitative fibrosis score. The relationship was negative with the encoder (Spearman’s ρ = −0.615) but positive without the encoder (ρ = 0.482). **(E, F)** Relationship between predicted PAX7 and α-SMA IHC densities. The encoder-based predictions preserved an inverse fibrosis–regeneration relationship (Spearman’s ρ = −0.520), whereas the no-encoder analysis produced a positive relationship (ρ = 0.460). Points represent individual human trauma RNA-seq samples; boxplots summarize within-interval distributions, and fitted curves are shown for visualization. Because matched human histology/IHC measurements were unavailable, these analyses assess between-sample heterogeneity, cross-phenotype biological coherence, and cross-species portability rather than direct external prediction accuracy.

## References

1. Ramos-Vara, J.A. Principles and Methods of Immunohistochemistry. Methods Mol Biol 1641, 115–128 (2017).

2. Wang, Z., Gerstein, M. & Snyder, M. RNA-Seq: a revolutionary tool for transcriptomics. Nat Rev Genet 10, 57–63 (2009).

3. Battle, A., et al. Genomic variation. Impact of regulatory variation from RNA to protein. Science 347, 664–667 (2015).

4. Liu, Y., Beyer, A. & Aebersold, R. On the Dependency of Cellular Protein Levels on mRNA Abundance. Cell 165, 535–550 (2016).

5. Vogel, C. & Marcotte, E.M. Insights into the regulation of protein abundance from proteomic and transcriptomic analyses. Nat Rev Genet 13, 227–232 (2012).

6. Prabahar, A., et al. Unraveling the complex relationship between mRNA and protein abundances: a machine learning-based approach for imputing protein levels from RNA-seq data. NAR Genom Bioinform 6, lqae019 (2024).

7. Schwanhausser, B. et al. Global quantification of mammalian gene expression control. Nature 473, 337–342 (2011).

8. Taylor, C.R. & Levenson, R.M. Quantification of immunohistochemistry--issues concerning methods, utility and semiquantitative assessment II. Histopathology 49, 411–424 (2006).

9. Conway, J. et al. Integration of deep learning-based histopathology and transcriptomics reveals key genes associated with fibrogenesis in patients with advanced NASH. Cell Rep Med 4, 101016 (2023).

10. Li, P. et al. Improving drug response prediction via integrating gene relationships with deep learning. Brief Bioinform 25 (2024).

11. Oliveira, A., Ferreira, J., Vieira, V., Sa, B. & Rocha, M. TROPPO: tissue-specific reconstruction and phenotype prediction using omics data. Bioinform Adv 5, vbaf113 (2025).

12. van Hilten, A. et al. Phenotype prediction using biologically interpretable neural networks on multi-cohort multi-omics data. NPJ Syst Biol Appl 10, 81 (2024).

13. Wu, Z., et al. Phenotype prediction in plants is improved by integrating large-scale transcriptomic datasets. NAR Genom Bioinform 6, lqae184 (2024).

14. Zeng, S. et al. G2PDeep-v2: A Web-Based Deep-Learning Framework for Phenotype Prediction and Biomarker Discovery for All Organisms Using Multi-Omics Data. Biomolecules 15 (2025).

15. Zhu, J. et al. Prediction of drug efficacy from transcriptional profiles with deep learning. Nat Biotechnol 39, 1444–1452 (2021).

16. Way, G.P. & Greene, C.S. Extracting a biologically relevant latent space from cancer transcriptomes with variational autoencoders. Pac Symp Biocomput 23, 80–91 (2018).

17. Hinton, G.E. & Salakhutdinov, R.R. Reducing the dimensionality of data with neural networks. Science 313, 504–507 (2006).

18. Taroni, J.N. et al. MultiPLIER: A Transfer Learning Framework for Transcriptomics Reveals Systemic Features of Rare Disease. Cell Syst 8, 380–394 e384 (2019).

19. Crum, R.J., et al. Transcriptomic, Proteomic, and Morphologic Characterization of Healing in Volumetric Muscle Loss. Tissue Eng Part A 28, 941–957 (2022).

20. Li, B. & Dewey, C.N. RSEM: accurate transcript quantification from RNA-Seq data with or without a reference genome. BMC Bioinformatics 12, 323 (2011).

21. Langmead, B., Trapnell, C., Pop, M. & Salzberg, S.L. Ultrafast and memory-efficient alignment of short DNA sequences to the human genome. Genome Biol 10, R25 (2009).

22. Leng, N. et al. EBSeq: an empirical Bayes hierarchical model for inference in RNA-seq experiments. Bioinformatics 29, 1035–1043 (2013).

23. Behre, A. et al. 3D Bioprinted Patient-Specific Extracellular Matrix Scaffolds for Soft Tissue Defects. Adv Healthc Mater 11, e2200866 (2022).

24. Bolstad, B.M., Irizarry, R.A., Astrand, M. & Speed, T.P. A comparison of normalization methods for high density oligonucleotide array data based on variance and bias. Bioinformatics 19, 185–193 (2003).

25. Law, C.W., Chen, Y., Shi, W. & Smyth, G.K. voom: Precision weights unlock linear model analysis tools for RNA-seq read counts. Genome Biol 15, R29 (2014).

26. Breiman, L. Random forests. Machine learning 45, 5–32 (2001).

27. Friedman, J.H. Greedy function approximation: a gradient boosting machine. Annals of statistics, 1189-1232 (2001).

28. Drucker, H., Burges, C., Kaufman, L., Smola, A. & Vapnik, V. (Cambridge, MA: MIT Press, 1997).

29. Hoerl, A.E. & Kennard, R.W. Ridge regression: Biased estimation for nonorthogonal problems. Technometrics 12, 55–67 (1970).

30. Tibshirani, R. Regression shrinkage and selection via the lasso. Journal of the Royal Statistical Society Series B: Statistical Methodology 58, 267–288 (1996).

31. Kingma, D. & Ba, J. Adam: A Method for Stochastic Optimization. 3rd International Conference for Learning Representations (2015).

32. Molder, F. et al. Sustainable data analysis with Snakemake. F1000Res 10, 33 (2021).

33. Yu, G., Wang, L.-G., Han, Y. & He, Q.-Y. clusterProfiler: an R package for comparing biological themes among gene clusters. Omics: a journal of integrative biology 16, 284–287 (2012).

34. Gu, Z., Gu, L., Eils, R., Schlesner, M. & Brors, B. “Circlize” implements and enhances circular visualization in R. (2014).

35. Keenan, A.B. et al. ChEA3: transcription factor enrichment analysis by orthogonal omics integration. Nucleic acids research 47, W212–W224 (2019).

