## Supplementary File 1 for "Seq2Pheno Enables Transcriptomic Phenotyping of Muscle Repair Across Regenerative Interventions and Human Trauma Injury": Supplementary_File_1_Seq2Pheno_User_Manual.html


### Seq2Pheno: an AI/ML-based pipeline to predict tissue phenotypes from RNA-seq data

Developed by **Peng Jiang, Ph.D.**  
 Assistant Professor,
Cleveland State University, Cleveland, OH, USA   
 Honorary Fellow,
University of Wisconsin–Madison, Madison, WI, USA   
 📧
p.jiang@csuohio.edu

---

#### Introduction

Tissue phenotypes such as fibrosis, macrophage polarization, and
regenerative responses are commonly evaluated using histological methods
such as Masson’s Trichrome staining and immunohistochemistry. While
informative, these approaches are labor-intensive, costly, and often
impractical for frozen biobank specimens. RNA-seq, by contrast, offers
scalable and cost-effective transcriptomic profiling but lacks direct
phenotypic readouts.

To address this gap, we developed **Seq2Pheno**, an
AI/ML framework designed to provide quantitative estimates of tissue
phenotypes from transcriptomic profiles. Seq2Pheno operates in two
stages. In the first stage, an encoder–decoder was trained on RNA-seq
profiles from 751 canine wound-healing biopsies spanning diverse
biological and perturbation contexts. This step compressed
high-dimensional transcriptomes into a compact latent representation
that distilled core biological signals while retaining the ability to
reconstruct the original data. In the second stage, subsets of samples
with paired histological measurements were used to train and evaluate
phenotype-prediction models. Phenotypes included fibrosis markers (e.g.,
α-SMA), fibrosis burden estimates (e.g., percent fibrosis and
semi-quantitative scoring), immunoregulatory macrophages (CD163),
macrophage activation (IBA-1 and MAC387), pro-inflammatory cytokine
(TNF-α), and regenerative markers such as PAX7.

**Input Files:** RNA-seq (counts per million, CPM)  

**Output:** Predicted tissue phenotype values (e.g.,
fibrosis burden, IHC optical density for α-SMA, CD163, IBA-1, MAC387,
TNF-α, and PAX7).

---

#### 📂 Tool Structure

```
Seq2Pheno/
├── Snakefile
├── Run_snakemake.sh
├── bin/
│   ├── 1_filter_genes_with_order.py
│   ├── 2_Ref_quantile_Normalization.py
│   ├── 3_log10_transform.py
│   ├── 4_Encoder.py
│   └── 5_ML_Pred.py
├── Input_files/
│   ├── Sandbox_CMP_Trunk_01.tsv
│   └── Sandbox_CMP_Trunk_02.tsv
├── Ref/
│   ├── Gene_names_with_order.tsv
│   ├── Reference_Rank_Ave_CPM.tsv
│   ├── scaler_parameters.tsv
│   ├── encoder_model.h5
│   ├── a-SMA/ (trained models + Best_Model.txt)
│   ├── CD163/ (trained models + Best_Model.txt)
│   ├── IBA-1/ (trained models + Best_Model.txt)
│   ├── MAC387/ (trained models + Best_Model.txt)
│   ├── PAX7/ (trained models + Best_Model.txt)
│   ├── Semi-fibrosis-score/ (trained models + Best_Model.txt)
│   ├── TNF-a/ (trained models + Best_Model.txt)
│   └── TZ_Percentage_Fibrosis/ (trained models + Best_Model.txt)
├── Outputs_Examples/
│   ├── Encoder/...
│   └── Pred_Phenotype/...
└── Outputs_<timestamp>/ (generated automatically)
```

---

#### ⚙️ System Requirements

- **Operating System:** Linux/macOS
- **Python:** ≥3.8
- **Snakemake:** ≥7.32.4
- **Recommended Hardware:** ≥8 GB RAM, ≥4 CPU cores
- **Optional GPU Support:** NVIDIA GPU with CUDA for
  TensorFlow acceleration

---

#### 📦 Software Dependencies

Python libraries: - numpy  
- pandas  
- scipy  
- scikit-learn  
- tensorflow (optional, for GPU support)  
- snakemake  
- joblib ← used for parallel processing in normalization and model
loading

---

#### 🛠 Installation

##### Conda (Recommended)

**CPU version:**

```
conda create -n seq2pheno python=3.8 snakemake numpy pandas scipy scikit-learn tensorflow joblib
conda activate seq2pheno
```

**GPU version:**

```
conda create -n seq2pheno_gpu python=3.8 snakemake numpy pandas scipy scikit-learn tensorflow-gpu joblib
conda activate seq2pheno_gpu
```

Make sure CUDA and cuDNN are installed properly for GPU
acceleration.

##### Alternative (pip)

```
pip install numpy pandas scipy scikit-learn snakemake tensorflow joblib
# or (legacy CUDA wheels)
pip install numpy pandas scipy scikit-learn snakemake tensorflow-gpu joblib
```

---

#### 🧪 Verify Installation

```
python3 -c "import numpy, pandas, scipy, sklearn, tensorflow, joblib; print('All libraries installed correctly.')"
```

Expected output:

```
All libraries installed correctly.
```

---

#### ⚠️ Python Interpreter Clarification

Seq2Pheno leverages Snakemake’s integrated Python script execution,
automatically selecting the Python interpreter based on your active
environment.

---

#### 🧩 Quick Start (Example input data can be found in Input\_files sub-folder)

This quick start runs the full pipeline on the **two included
example matrices** located in `Input_files/`: -
`Sandbox_CMP_Trunk_01.tsv` -
`Sandbox_CMP_Trunk_02.tsv`

> Each example file is a **CPM matrix with samples as rows and
> genes as columns**, with the first column named
> `Sample`.

##### 1) Run the pipeline

From the repository root:

```
# Option A: use the provided script (adjust cores if needed)
bash Run_snakemake.sh

# Option B: run Snakemake directly
snakemake --cores 8
```

##### 2) Examine generated outputs

A timestamped directory is created, e.g.,
`Outputs_2025-07-04-1200/`, containing:

```
Outputs_<timestamp>/
├── Encoder/
│   ├── Sandbox_CMP_Trunk_01.gene_filter_order.tsv
│   ├── Sandbox_CMP_Trunk_01.gene_filter_order.Unmatched_Genes_Log.txt
│   ├── Sandbox_CMP_Trunk_01.Ref_Normalized_CPM.tsv
│   ├── Sandbox_CMP_Trunk_01.log10_Ref_Normalized_CPM.tsv
│   ├── Sandbox_CMP_Trunk_01.encoder.tsv
│   └── (corresponding files for Sandbox_CMP_Trunk_02)
└── Pred_Phenotype/
    ├── Sandbox_CMP_Trunk_01.Phenotype_Pred.tsv
    └── Sandbox_CMP_Trunk_02.Phenotype_Pred.tsv
```

##### 3) Preview predictions

```
# Show header and first 3 rows for Trunk 01 predictions
head -n 4 Outputs_*/Pred_Phenotype/Sandbox_CMP_Trunk_01.Phenotype_Pred.tsv
```

**Expected columns:**

```
Sample  a-SMA   CD163   IBA-1   MAC387  PAX7    Semi-fibrosis-score TNF-a   TZ_Percentage_Fibrosis
```

##### 4) (Optional) Sanity check vs. provided example outputs

We provide expected results under `Outputs_Examples/`. You
can compare your run to those files:

```
# Compare the phenotype predictions (ignores timestamped output path)
diff -q Outputs_Examples/Pred_Phenotype/Sandbox_CMP_Trunk_01.Phenotype_Pred.tsv        Outputs_*/Pred_Phenotype/Sandbox_CMP_Trunk_01.Phenotype_Pred.tsv

diff -q Outputs_Examples/Pred_Phenotype/Sandbox_CMP_Trunk_02.Phenotype_Pred.tsv        Outputs_*/Pred_Phenotype/Sandbox_CMP_Trunk_02.Phenotype_Pred.tsv
```

---

#### 🛠 Modifying the Snakemake Workflow

The pipeline is defined in the `Snakefile` at the project
root. To edit:

```
nano Snakefile
```

Common modification:

```
INPUT_DIR = "Input_files"  # change to match your dataset location
```

---

#### 📥 Input Files (Format)

- Place tab-separated CPM matrices in the `Input_files/`
  directory.
- **Orientation:** the first column is
  `Sample` (sample IDs), and the remaining columns are gene
  symbols (one column per gene).
- Filenames should end with `.tsv` (e.g.,
  `MyCohort.tsv`).

**Example:**

```
Input_files/
├── Sandbox_CMP_Trunk_01.tsv
└── Sandbox_CMP_Trunk_02.tsv
```

---

#### 📤 Output Files (What the pipeline produces)

- **Encoder/ (intermediate):**
  - `<trunk>.gene_filter_order.tsv` (reordered/filtered
    gene matrix)
  - `<trunk>.gene_filter_order.Unmatched_Genes_Log.txt`
    (genes not found in reference; informational)
  - `<trunk>.Ref_Normalized_CPM.tsv` (reference
    rank-based quantile normalized CPM)
  - `<trunk>.log10_Ref_Normalized_CPM.tsv` (log10
    transformed)
  - `<trunk>.encoder.tsv` (latent representation)
- **Pred\_Phenotype/ (final):**
  - `<trunk>.Phenotype_Pred.tsv` (columns:
    `Sample`, `a-SMA`, `CD163`,
    `IBA-1`, `MAC387`, `PAX7`,
    `Semi-fibrosis-score`, `TNF-a`,
    `TZ_Percentage_Fibrosis`)

---

#### 📚 Workflow Summary

1. **Filter & reorder genes
   (`bin/1_filter_genes_with_order.py`)** – aligns input
   genes to `Ref/Gene_names_with_order.tsv`; logs unmatched
   genes.
2. **Reference rank-based normalization
   (`bin/2_Ref_quantile_Normalization.py`)** – maps CPM
   ranks to `Ref/Reference_Rank_Ave_CPM.tsv` (parallelized with
   joblib).
3. **Log10 transform
   (`bin/3_log10_transform.py`)** – stabilizes expression
   distributions.
4. **Encoding (`bin/4_Encoder.py`)** – scales
   using `Ref/scaler_parameters.tsv` and encodes with
   `Ref/encoder_model.h5`.
5. **Phenotype prediction
   (`bin/5_ML_Pred.py`)** – applies phenotype-specific
   models in `Ref/*/Best_Model.txt` to produce final
   predictions.

---

#### 📝 Citation

Jiang, P. et al. (2025) *Seq2Pheno: Predicting Tissue Phenotypes
from RNA-seq Data.*

---

#### ⚖️ License

Seq2Pheno tool is licensed under the **Non-Commercial MIT
License (NC-MIT)**.

**Copyright (c) 2025 Peng Jiang**

Permission is hereby granted, free of charge, to any person obtaining
a copy  
of this software and associated documentation files (the “Software”), to
deal  
in the Software without restriction, including without limitation the
rights  
to use, copy, modify, merge, publish, and distribute copies of the
Software,  
**for non-commercial purposes only**, subject to the
following conditions:

1. **Non-Commercial Use:** The Software and its
   derivatives may be used, copied,  
   and modified solely for non-commercial research, academic, or
   educational  
   purposes. Any commercial use — including but not limited to selling,
   licensing,  
   or incorporating the Software into a commercial product or service —
   is  
   **prohibited without prior written permission** from the
   copyright holder.
2. **Attribution:** The above copyright notice and this
   permission notice shall  
   be included in all copies or substantial portions of the
   Software.

---

**Disclaimer:**  
THE SOFTWARE IS PROVIDED “AS IS”, WITHOUT WARRANTY OF ANY KIND, EXPRESS
OR  
IMPLIED, INCLUDING BUT NOT LIMITED TO THE WARRANTIES OF
MERCHANTABILITY,  
FITNESS FOR A PARTICULAR PURPOSE AND NONINFRINGEMENT. IN NO EVENT SHALL
THE  
AUTHORS OR COPYRIGHT HOLDERS BE LIABLE FOR ANY CLAIM, DAMAGES OR
OTHER  
LIABILITY, WHETHER IN AN ACTION OF CONTRACT, TORT OR OTHERWISE, ARISING
FROM,  
OUT OF OR IN CONNECTION WITH THE SOFTWARE OR THE USE OR OTHER DEALINGS
IN THE  
SOFTWARE.

---

#### 📬 Contact

**Peng Jiang, Ph.D.**  
**Assistant Professor (Tenure-track)**  
 Center for Gene
Regulation in Health and Disease  
 Center for Applied Data Analysis
and Modeling  
 Cleveland State University, 2121 Euclid Ave, Cleveland,
OH 44115, USA  
 **Honorary Fellow**  
 School of
Medicine and Public Health (SMPH)  
 University of Wisconsin–Madison,
750 Highland Avenue, Madison, WI 53705, USA  
  
 📧
p.jiang@csuohio.edu
